# FunDLM: A Foundation DNA Language Model for Fungi

**DOI:** 10.64898/2026.11.26.769524

**Authors:** Nikesh Gyawali, Azam Moradi, Ravi Bika, Lidia Calderon, Hui Liu, Jose C. Huguet-Tapia, Carson Andorf, HyeSeon Kim, David E. Cook, Frank White, Doina Caragea, Sanzhen Liu

## Abstract

**Background:** Fungi are important pathogens and biotechnology resources, but lack a broadly applicable fungal DNA language model. Models trained on diverse fungal genomes can support functional interpretation of genomic variants and a broad range of genomic tasks.

**Results:** We introduce FunDLM, a family of four DNA language models pretrained on 426 fungal reference assemblies spanning 217 genera and 14.3 Gb of sequence. Without task-specific training, FunDLM-Medium-1024bp distinguished phenotype-associated missense variants of *Saccharomyces cerevisiae* from synonymous controls with an area under the receiver operating characteristic curve (AUROC) of 0.875. It performed comparably to Evo 2, a generalist model with about 15 times more parameters, and better than Nucleotide Transformer v3. The model also recognized mutations that disrupt start codons or introduce premature stop codons in *S. cerevisiae* and the blast fungus *Pyricularia oryzae*. Its scores for missense variants, computed from DNA alone, correlated with those of protein language models in *S. cerevisiae* and two *Fusarium* species (Pearson correlation 0.57–0.75). After fine-tuning, FunDLM-Small-1024bp identified supernumerary chromosome sequences in four *Pyricularia* isolates not used for training (average precision 0.884), and FunDLM-Medium-1024bp recognized centromeres on a chromosome withheld from training (AUROC 0.908). Fine-tuned models also predicted three histone modifications in an isolate and on chromosomes not used for training (AUROC 0.910–0.996).

**Conclusions:** FunDLM provides reusable sequence representations for assessing functional impacts of fungal variants as well as annotation of genomic and epigenomic features. The released models, data, code, and benchmarks support applications across fungal species.

## 1 Background

Fungi play diverse essential ecological and economic roles, including inciting diseases in plants and animals [1, 2]. The World Health Organization’s first “Fungal Priority Pathogens List” formally recognized invasive fungal disease as a global threat, classifying *Candida auris*, *Cryptococcus neoformans*, *Aspergillus fumigatus*, and *Candida albicans* as “critical priority” pathogens [3, 4]. Fungal plant pathogens such as *Pyricularia oryzae*, *Zymoseptoria tritici*, *Fusarium graminearum*, and *Puccinia graminis* cause significant yield losses and threaten food security [5, 6]. Industrial genera include *Saccharomyces*, *Aspergillus*, *Penicillium*, and *Trichoderma* and are important in brewing, baking, biofuel production, and the supply of protein products [1, 7].

Genomic DNA sequences encode the information underlying diverse biological features and functions, and DNA foundation language models have emerged to facilitate the comprehension and analysis of the large amount of sequence data [8]. DNABERT applied the BERT encoder, a transformer-based language model, to the human genome split into overlapping k-mers and demonstrated that masked language modeling, in which part of the sequence is hidden and the model learns to predict it from the surrounding sequence, yields models that are useful for the prediction of promoters, splice-sites, and transcription factor binding sites [9–11]. DNABERT-2, pre-trained on 135 genomes from species across kingdoms, replaced the overlapping k-mers with Byte-Pair Encoding (BPE), which divides the sequence into non-overlapping units (tokens) and thereby eliminates the redundancy between neighboring tokens and shortens the sequence that the model has to process [12]. Later transformer language models were scaled to larger sizes and longer contexts. Nucleotide Transformer (NT), for example, trained transformers with up to 2.5 billion parameters on 3,202 human and 850 multispecies genomes [8]. GENA-LM extended context windows to 36 kb using sparse attention and recurrent memory [13]. NTv3 combined single-nucleotide resolution with up to 1 Mb context in a U-Net-like architecture, pre-trained on roughly 9 trillion base pairs and post-trained on about 16,000 functional tracks (genome-wide experimental profiles) across 24 species from multiple kingdoms [14]. In parallel, attention-free long-context architectures emerged. HyenaDNA used implicit convolutions to reach 1 M-token context at single-nucleotide resolution [15], and Evo and Evo 2 scaled the StripedHyena model to 7B and 40B parameters on prokaryotic and then pan-domain genomic data, enabling generative design at the genome scale [16, 17]. GROVER instead optimized a BPE vocabulary for the human genome through next-k-mer prediction [18]. These models are generalists, and several include fungal genomes in their training data. Generalist models vary in tokenization strategies, context window lengths, and taxonomic breadth, and performance depends on the task and taxonomic distance (Table S1).

Kingdom-specific DNA language models have predicted sequence features and variant effects more accurately than larger generalist models on within-kingdom tasks. GPN, a convolutional neural network model, was pre-trained on the unaligned genome sequences of *Arabidopsis thaliana* and seven other *Brassicales* species and achieved state-of-the-art prediction of variant effects without any task-specific training (zero-shot), in part by giving repetitive sequences less weight during training [19]. GPN-MSA extended this to alignment-informed training on the human genome [20]. AgroNT scaled a Nucleotide-Transformer-style encoder to 1 billion parameters across 48 genomes of edible plants and released the Plants Genomic Benchmark dataset [21]. PlantCaduceus, a Caduceus/Mamba model with reverse-complement parameter sharing, was pre-trained on 16 angiosperm genomes and transferred translation-initiation, splice-site, and variant-effect predictions from *Arabidopsis* to maize across ∼160 million years of divergence [22]. In maize, PlantCaduceus outperformed the best previous DNA language model by 1.45-fold for splice donor sites and 7.23-fold for translation initiation sites, measured as the area under the precision-recall curve. Most recently, PlantCAD2 was scaled to 676M parameters on 65 angiosperm genomes with an 8,192-bp context, and the model was more accurate than the 7B-parameter Evo 2 on 10 of 12 zero-shot tasks that test whether a model recognizes evolutionarily conserved sequence [23]. Together, these studies show that concentrating pre-training data on a taxonomic neighborhood, combined with model designs suited to DNA such as reverse-complement parameter sharing, single-nucleotide resolution, and bidirectional sequence modeling, can yield more accurate predictions than larger generalist models within the kingdom.

The fungal kingdom includes highly diverse species that have evolved over the last billion years [24]. Thousands of high-quality fungal genomes are publicly available through portals, including GenBank [25] and MycoCosm [1], and they vary widely in size and composition; repeat content alone ranges from roughly 1-2% to more than 80% [6, 26]. Fungi display various forms of genome compartmentalization across the kingdom [5, 6, 27], and lineage-specific phenomena such as repeat-induced point mutation [28], supernumerary chromosomes [29], and rapidly diverging centromeres [30] further shape fungal gene content and chromosome stability. Analyses for effector discovery, variant interpretation, and supernumerary chromosomes and centromeres would therefore benefit from transferable, self-supervised sequence representations. However, fungal DNA language models are few and narrow in scope. Most deep-learning tools for fungal sequences are supervised and task-specific. Helixer, for example, predicts gene structures [31], DeepBGC identifies secondary-metabolite gene clusters [32], MiniC classifies supernumerary mini-chromosome sequences [33], and MycoCirc predicts circular RNAs across fungi [34]. Self-supervised fungal DNA language models are built for specific purposes. Species-LM is trained on 5’- and 3’-UTR flanking regions rather than complete genomes [35], and the language model underlying Shorkie was pre-trained on 165 genomes of the budding-yeast clade and is fine-tuned for gene-expression prediction in *Saccharomyces cerevisiae* [36]. The Shorkie authors also pre-trained a version on 1,341 genomes spanning the fungal kingdom, but it predicted gene expression in *S. cerevisiae* less well than the version pre-trained on the budding-yeast clade [36].

To address the lack of a self-supervised DNA foundation model that is trained on complete genomes from across the fungal kingdom, we developed FunDLM, a family of four fungal DNA language models pre-trained on 426 fungal reference assemblies. We evaluated the models in two ways. Without task-specific training (zero-shot), we asked whether they separate functional variants from control variants in budding yeast and in the distantly related blast fungus, and how they compare with the generalist models Evo 2 and NTv3 when all models are scored in the same way. After task-specific fine-tuning, we asked whether they recognize supernumerary mini-chromosomes and centromeres and predict the genomic domains of three histone post-translational modifications in *P. oryzae*, which causes blast diseases in diverse grasses [37].

## 2 Results

### 2.1 A fungal DNA language model trained on 426 reference genomes

FunDLM was pre-trained on 426 genomes, one representative genome per species, totaling 14.31 billion base pairs (Fig. 1; Table S2). Pre-training teaches the model to predict hidden nucleotides from the surrounding sequence, without requiring functional labels. The collection contains 215 chromosome-level and 211 complete assemblies, with assembly sizes from 2.2 to 168.6 Mb (median 34.0 Mb) and GC contents from 26.5% to 67.5% (median 48.0%). By NCBI taxonomy, 284 assemblies belong to Ascomycota (62% of the sequences), 131 to Basidiomycota (36%), and 11 to other phyla: 7 Microsporidia, 2 Mucoromycota, 1 Glomeromycota, and 1 Mortierellomycota. The seven Microsporidia genomes yielded few matches to conserved fungal proteins, so we included them in pre-training but excluded them from the phylogenetic analysis. A tree inferred from 527 conserved single-copy genes grouped the 284 Ascomycota and 131 Basidiomycota into two distinct clades. Sordariomycetes was the most represented class, with 95 assemblies (Fig. 1B; see Methods). Genus *Fusarium* contributes the largest proportion (6.3%) of the total pre-training data, followed by *Tricholoma*, *Epichloë*, *Aspergillus*, and *Colletotrichum* (Table S2).

**Fig. 1.**
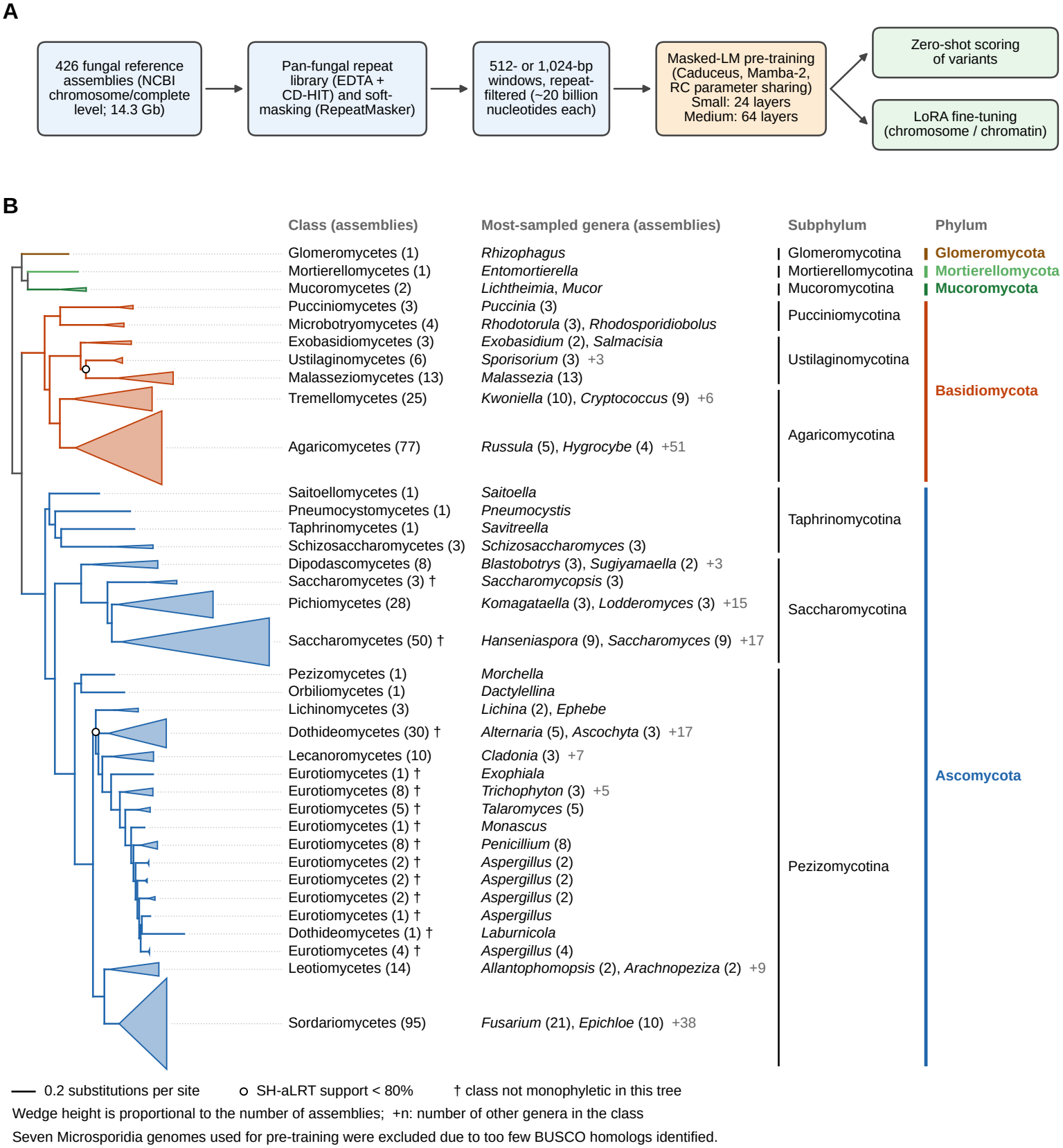
The FunDLM workflow and pre-training dataset. (**A**) Data preparation, pre-training on 426 assemblies, and evaluation. (**B**) Maximum-likelihood tree inferred from 527 concatenated BUSCO proteins in 419 assemblies. The seven Microsporidia assemblies were excluded from the tree. Each wedge groups tips from one NCBI class; its height reflects the number of assemblies. A dagger marks a class that occurs in more than one clade. Columns identify the class, its most-sampled genera, subphylum, and phylum. Branch colors indicate phylum, and open circles mark SH-aLRT support below 80%.

Each genome was soft-masked with a pan-fungal repeat library that was *de novo* built by identifying repeats per genome using EDTA [38], followed by clustering with CD-HIT [39, 40] to remove redundancy. Each soft-masked genome was tiled into half-overlapping 512- or 1,024-bp context windows. Context windows that were entirely repeat-masked, or that had a repeat index above 5 (the median count of a window’s 15-mers in its own genome), were removed (see Methods), leaving 39.0 million 512-bp and 20.4 million 1,024-bp training windows (about 20 billion total nucleotides at each context length; Fig. 1A). This filtering strategy was chosen after a preliminary comparison of small proxy models, in which removing fully masked windows and applying a moderate repeat-index cutoff gave better zero-shot separation (that is, separation without any task-specific training) of yeast missense variants from synonymous controls than no filtering (see Methods; Note S1).

FunDLM adopts the Caduceus design [41] with bidirectional Mamba-2 state-space blocks [42, 43], in which each layer processes the sequence and the reverse complement using shared parameters, making predictions equivariant to strand orientation [44, 45]; that is, a sequence and its reverse complement receive consistent predictions. It follows the single-nucleotide, masked-language-modeling recipe that proved effective in PlantCaduceus and PlantCAD2 [22, 23]. Two model sizes were pre-trained, named Small and Medium, with 88 and 471 million unique parameters, respectively (176 and 938 million when the weights shared by the two reading directions of the sequence are counted for each direction), at context lengths of 512 and 1,024 bp. This resulted in four models: FunDLM-Small-512bp, FunDLM-Small-1024bp, FunDLM-Medium-512bp, and FunDLM-Medium-1024bp (Table 1).

**Table 1.** The four FunDLM models. Model names omit the FunDLM- prefix. Context is the sequence length used during model pre-training. Parameters are given as unique stored parameters and, in parentheses, with the weights shared by the two reading directions of the sequence counted for each direction. Sequences per step is the effective batch size; nucleotides seen is steps × sequences per step × context, and epochs is this number divided by the training nucleotides of the corresponding dataset. Architectural and optimization settings are provided in Methods.

| Model | Context (bp) | Layers | Parameters (millions) | Sequences per step | Steps | Nucleotides seen (billions) | Epochs | GPUs |
|---|---|---|---|---|---|---|---|---|
| Small-512bp | 512 | 24 | 88 (176) | 512 | 240,000 | 62.9 | 3.1 | 1 RTX 4080 |
| Small-1024bp | 1,024 | 24 | 88 (176) | 512 | 240,000 | 125.8 | 6.0 | 1 B200 |
| Medium-512bp | 512 | 64 | 471 (938) | 512 | 240,000 | 62.9 | 3.1 | 8 A100 |
| Medium-1024bp | 1,024 | 64 | 471 (938) | 512 | 240,000 | 125.8 | 6.0 | 8 A100 |

### 2.2 FunDLM separates phenotype-associated missense variants from synonymous mutations

We first asked whether the pre-trained models, without fine-tuning, assign lower likelihoods to missense variants with previously described functional consequences. The variant positions were masked, and the logarithm of the ratio of the probability assigned to the mutation and that assigned to the original nucleotide in the reference genome was determined. A more negative score means that the model considers the mutant nucleotide less likely than the reference nucleotide in that sequence context. Because the models learned what to expect from genomes shaped by natural selection, an unexpected nucleotide suggests a deleterious impact from the mutant allele. Conceptually, we refer to the score as the substitution impact (SI) score. The benchmark compares 5,526 *S. cerevisiae* missense variants that were experimentally demonstrated to cause phenotypic changes against 9,982 synonymous substitutions (see Methods). It is important to note that phenotype-associated alleles need not be deleterious in every condition, and not all synonymous variants would be completely neutral [46, 47], although how often synonymous mutations affect fitness is debated [48]. Imperfect labels are expected to reduce the measured separation between functional and neutral variants, but the benchmark remains informative (see Discussion).

The degree to which the scores separated phenotype-associated missense variants from synonymous controls was quantified using the area under the receiver operating characteristic curve (AUROC) and average precision (AP) (see Methods). AUROC is the probability that a randomly chosen positive variant is ranked above a randomly chosen control. AP summarizes the precision-recall curve of the positive class. Precision is the fraction of variants ranked above a cutoff that are positives, and recall is the fraction of all positives ranked above it. Unlike AUROC, the AP expected from a random ranking equals the fraction of positives. Therefore, AP is particularly informative when the classes are unbalanced. All four models ranked the missense variants above the synonymous controls (Fig. 2A,B). Medium-1024bp performed best, with an AUROC of 0.875 (95% confidence interval (CI) 0.867–0.881) and an AP of 0.865, compared with an expected AP of 0.356 with a random ranking. Small-1024bp outperformed Medium-512bp despite having approximately fivefold fewer parameters (0.807 vs 0.749 AUROC). Because the 1,024-bp models were also trained on more nucleotides (Table 1), this comparison does not separate the effect of context length from that of training budget.

**Fig. 2.**
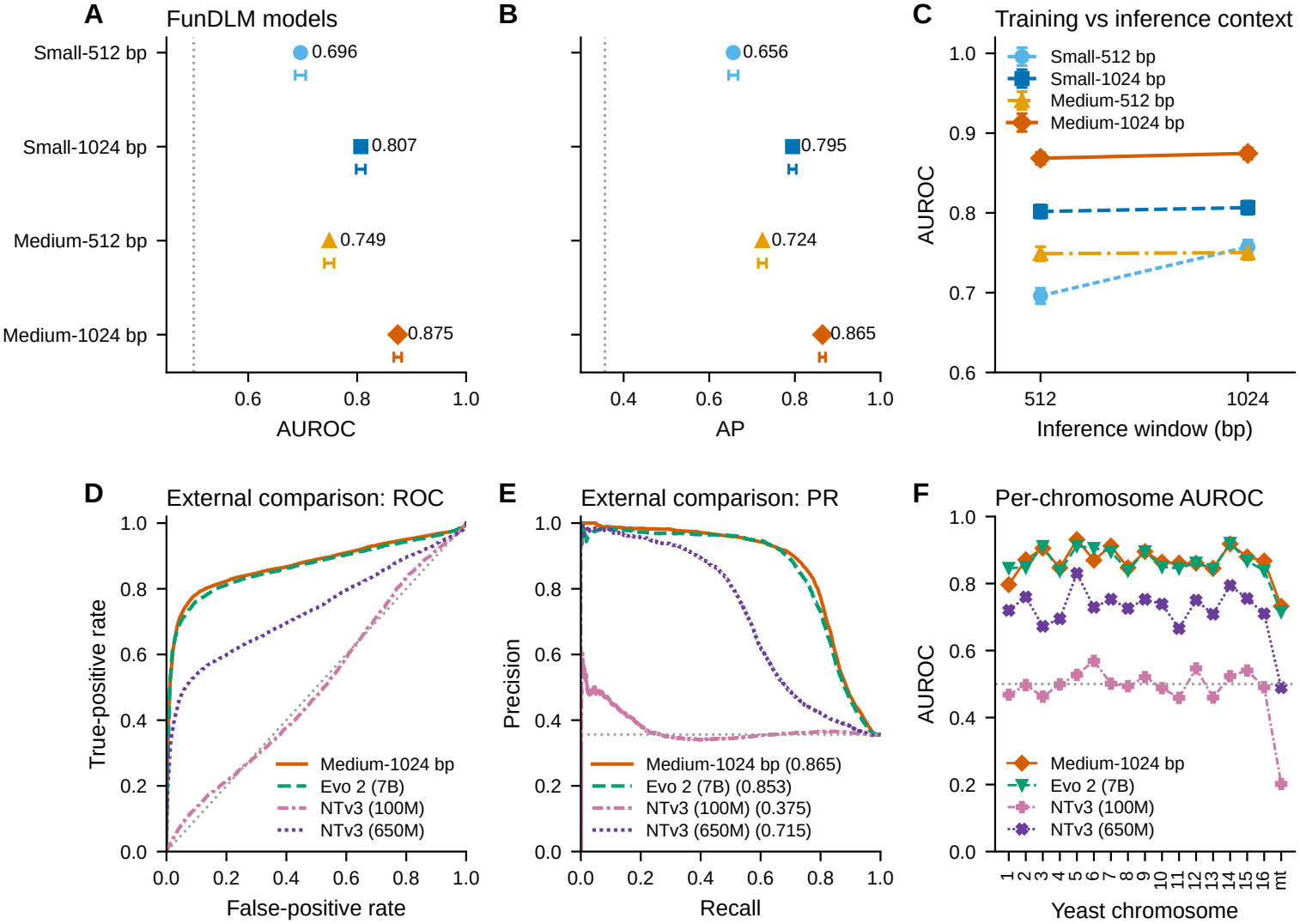
Zero-shot separation of phenotype-associated yeast missense variants from synonymous controls. Every panel is based on the same 5,526 phenotype-associated missense variants and 9,982 synonymous controls. (**A**,**B**) AUROC and average precision (AP) for the four FunDLM models. The 95% intervals, from 2,000 resamples of the variants, paired across models and stratified by class, are at most 0.022 wide and are drawn as short horizontal bars just below the markers; their values are given in Table S3. Higher AUROC and AP indicate better separation; the AP reference is the fraction of the positive class, 0.356. (**C**) Each trained model was evaluated on the same variants with 512-bp and 1,024-bp input windows. A line that rises from 512-bp to the 1,024-bp input means that the longer input improved the AUROC, and a nearly flat line means that it made little difference. (**D**,**E**) Receiver operating characteristic (ROC) and precision-recall (PR) curves for FunDLM-Medium-1024bp and the selected generalist models, all scored on the same 1,024-bp context windows. (**F**) AUROC by chromosome; mt, mitochondrial genome.

The higher performance of the 1,024-bp models could come from their training or from the longer sequence they read when scoring a variant. To distinguish the two, we scored the same variants with every model at both input lengths (Fig. 2C; see Methods). The performance of 1,024-bp models declined slightly when given only the central 512 bp (AUROC 0.868 versus 0.875 for Medium-1024bp and 0.802 versus 0.807 for Small-1024bp), whereas a 1,024-bp input helped to improve the performance of only one of the two 512-bp models (Small-512bp rose from 0.696 to 0.757 whereas, Medium-512bp had AUROC of 0.749 versus 0.750). The advantage of the 1,024-bp models therefore comes mainly from how they were trained rather than from the additional DNA bases on either side of the variants when their scores are calculated. To understand how FunDLM compares with generalist models that were not trained specifically for fungal genomes, we compared FunDLM-Medium-1024bp with Evo 2 (7 billion parameters) [17] and the 100M- and 650M-parameter Nucleotide Transformer v3 (NTv3) models [14]. All models were evaluated on the same variants and read the same 1,024-bp context windows. FunDLM and NTv3 used masked, bidirectional scoring, which uses the bases on both sides of the masked variant. Since Evo 2 is a causal model that predicts each base from the bases before it, we scored it, as in the Evo 2 study, by the change in the log-likelihood of the whole window when the reference base is replaced by the alternate base (see Methods). FunDLM had the highest AUROC and AP (0.875 and 0.865), followed closely by Evo 2 (0.866 and 0.853), then NTv3-650M (0.736 and 0.715) and NTv3-100M (0.505 and 0.375; Fig. 2D,E). The advantage of FunDLM over Evo 2 was small (AUROC difference 0.009, 95% CI 0.002–0.014; AP difference 0.012, CI 0.005–0.019) (Table S3 and Table S4). The interval for the AUROC difference changed little when whole chromosomes rather than individual variants were resampled to allow for correlated variants on the same chromosome (0.001-0.014; Fig. S1D).

The missense and synonymous groups contained different percentages of particular DNA changes, such as A-to-G or C-to-T substitutions, and variants from different chromosomes. We recalculated the AUROC after adjusting the contribution of each variant to ensure the percentages were the same in both groups. After balancing substitution type, Medium-1024bp remained ahead of Evo 2 (AUROC 0.877 versus 0.870); after balancing both substitution type and chromosome of origin, Evo 2 ranked slightly above it (0.872 versus 0.869) (Fig. S1A-C). Per chromosome, Medium-1024bp ranked above Evo 2 on 10 of the 16 nuclear chromosomes and on the mitochondrial genome, where every model ranked variants less well than on any nuclear chromosome (Fig. 2F). Thus, FunDLM-Medium-1024bp and Evo 2 remain close.

The curated missense variants come from 1,256 genes, whereas the synonymous controls were drawn from all genes. Part of the separation could reflect which genes the variants lie in rather than the variants themselves. When we restricted the controls to the 2,914 synonymous variants located in 998 of the curated genes, the rankings were nearly unchanged, with an AUROC of 0.867 for Medium-1024bp, 0.859 for Evo 2, and 0.726 for NTv3-650M (Table S5).

As a check that does not depend on curated phenotypes, we asked whether the models distinguish rare from common variants among 1,011 *S. cerevisiae* isolates [49]. Because purifying selection keeps harmful alleles at low frequency, rare variants are expected to include a larger share of deleterious alleles than the common ones [19]. We sampled 5,000 rare (allele count of 1 or 2) and 5,000 common (allele frequency at least 5%) variants for each of the missense and synonymous classes (see Methods). All models gave rare missense variants more negative scores than common ones, but the separation was modest, as expected for population data in which many rare variants are neutral. The AUROC was 0.621 for Medium-1024bp, 0.622 for Evo 2 (difference *−*0.001, 95% CI *−*0.010 to 0.008), 0.570 for NTv3-650M, and 0.607 for the protein model ESM1v [50] on the same variants. Rare and common synonymous variants were almost indistinguishable (AUROC 0.51–0.52 for all three DNA models tested), as expected for changes that rarely affect fitness (Table S6).

Collectively, on missense variants, FunDLM performed comparably to Evo 2 and exceeded NTv3. Evo 2 has about 15 times more parameters (7 billion versus 471 million unique parameters) and was trained on roughly 19 times more nucleotides (2.4 trillion [17] versus 125.8 billion; Table 1), drawn from genomes across all domains of life. The larger NTv3 model has 650 million parameters and was pre-trained on a dataset of roughly 9 trillion base pairs, also from all domains of life [14].

### 2.3 FunDLM SI scores are correlated with ESM protein-model SI scores in yeast and *Fusarium*

To assess whether DNA-based SI scores agree with protein-model scores, we compared Medium-1024bp with masked-marginal protein scores computed from five protein Evolutionary Scale Models (ESM) families: ESM1b [51], ESM1v [50], ESM2 [52], ESM3 [53], and ESM Cambrian (ESMC) [54]. Each protein model scored the amino-acid changes encoded by the same 5,526 yeast variants across 1,256 proteins. Pearson correlation, which measures linear agreement between scores, ranged from 0.576 to 0.752, and Spearman correlation, which compares their ranks, ranged from 0.570 to 0.762 (Fig. 3A,B; Table S7). ESM models use protein sequences and can accurately predict the functional effects of mutations [50]. In contrast, FunDLM uses only DNA sequences. Despite this difference, FunDLM produced variant rankings that were broadly consistent with those from all five protein-model families. This agreement suggests that the DNA sequence patterns FunDLM learned reflect constraints on the encoded proteins.

**Fig. 3.**
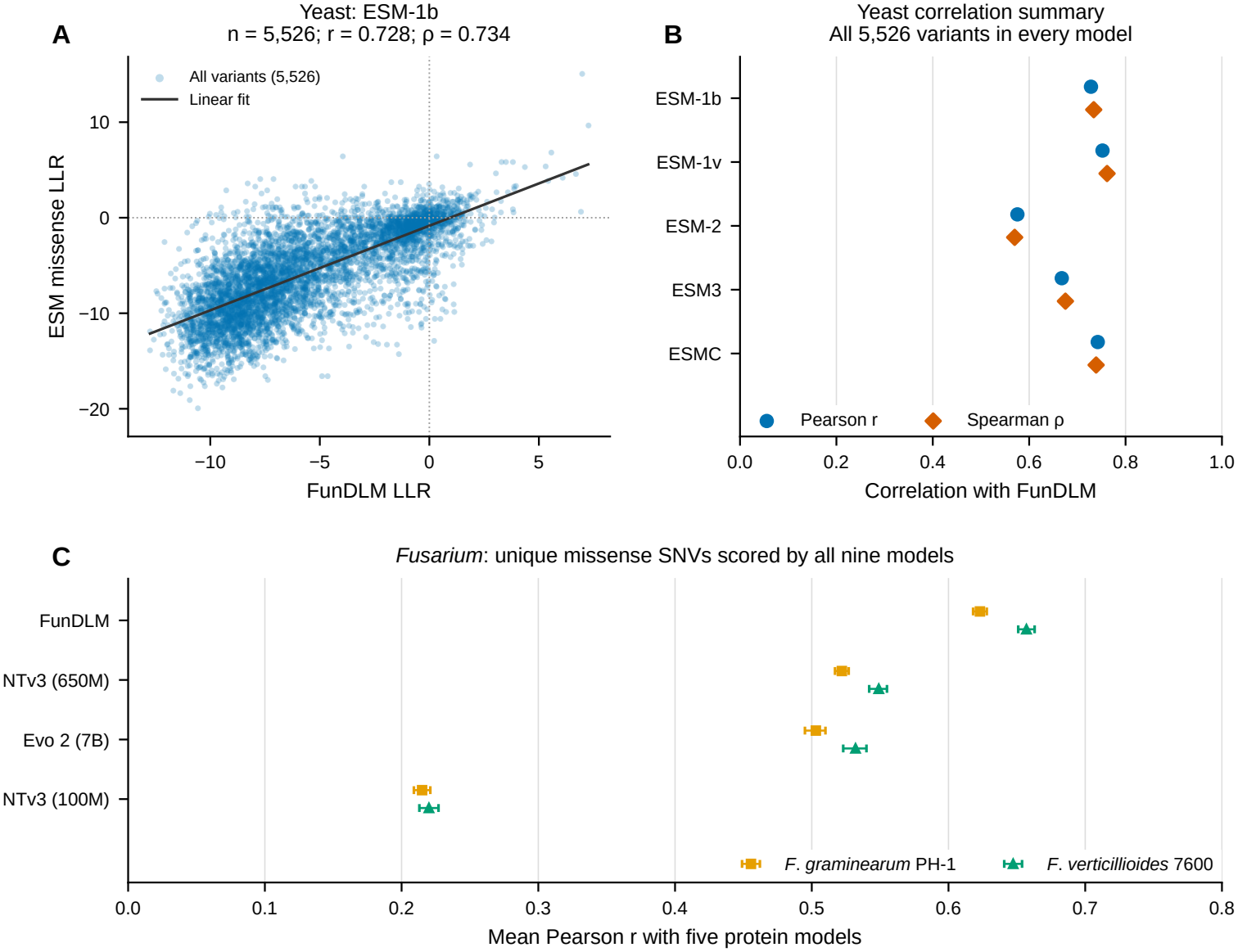
DNA–protein score agreement in yeast and Fusarium. FunDLM denotes FunDLM-Medium-1024bp model. (**A**) FunDLM and ESM1b protein scores for the same 5,526 validated yeast variants. The axes show the SI score for each model, which is the log-likelihood ratio (LLR) of the alternate to the reference nucleotide or amino acid; a more negative value indicates a stronger reference preference. The line is a least-squares fit (Pearson *r*=0.728, Spearman *ρ*=0.734; both *P <* 10*^−^*^300^). (**B**) Pearson *r* and Spearman *ρ* for all five protein-model families on the yeast cohort. (**C**) Mean Pearson correlation with the five protein families for each DNA model on unique *Fusarium* missense single-nucleotide variants (SNVs): 423,959 found among 512 *F. graminearum* isolates (reference genome PH-1) and 218,381 found among 113 *F. verticillioides* isolates (reference genome 7600). Error bars are pointwise 95% intervals from 2,000 paired resamples of genes within each genome; most are smaller than markers. These correlations measure agreement between models, not experimental confirmation of variant effects.

To assess DNA–protein model agreement beyond budding yeast, we extended this comparison to natural missense polymorphisms in two *Fusarium* species: polymorphisms among 512 *Fusarium graminearum* isolates using the PH-1 reference genome [55], and polymorphisms among 113 *Fusarium verticillioides* isolates using the 7600 reference genome [56] (625 isolates in total; Table S8). Both reference genomes were included in the pre-training data. For each single-nucleotide variant (SNV) causing the missense mutation, we compared the SI scores of the four DNA models and five protein models. FunDLM and NTv3 scored the nucleotide change with a masked log-likelihood ratio and Evo 2 with the change in the log-likelihood of the whole window, while the protein models scored the corresponding amino-acid change with the reference residue visible (wild-type-marginal scoring; see Methods; Note S2). We retained 642,340 unique missense SNVs scored by all nine models, 423,959 in *F. graminearum* and 218,381 in *F. verticillioides* (Note S2). FunDLM-Medium-1024bp had the highest Pearson correlation with each of the five protein models in both species (*r* = 0.566 *−* 0.661 in *F. graminearum* and *r* = 0.598 *−* 0.695 in *F. verticillioides* (all *P <* 10*^−^*^300^; Fig. S2). The mean Pearson correlation with the five protein families was 0.623 in *F. graminearum* and 0.657 in *F. verticillioides* for FunDLM, compared with 0.522 and 0.549 for NTv3-650M, 0.503 and 0.532 for Evo 2, and 0.215 and 0.220 for NTv3-100M (Fig. 3C). FunDLM’s advantage over the second-best model, NTv3-650M, was 0.101 in *F. graminearum* (95% CI, 0.097–0.106) and 0.109 in *F. verticillioides* (95% CI, 0.103-0.114). Based on the Spearman correlation, FunDLM also had the highest mean agreement with the protein models (0.540 and 0.565 in the two species), followed by Evo 2 (o.507 and 0.531) and NTv3-650M (0.430 and 0.451) (Table S7).

Agreement between models does not show that either model is correct. We therefore tested whether the scores track purifying selection in these populations, a test that does not require annotation labels. If the scores capture functional constraints, alleles that rank as more deleterious should also be rarer. In the missense cohort, more negative scores were associated with a lower minor allele frequency (MAF) for all nine models. FunDLM and Evo 2 showed the strongest associations between score and MAF with Spearman *ρ* ranging 0.200–0.204 and 0.199–0.216, respectively, followed by the five protein models with Spearman *ρ* ranging 0.143–0.192 and NTv3-650M with 0.124–0.134. Among the 1% of variants that FunDLM ranked as most deleterious, the odds of being rare (MAF *<*1%) were about three times those of the remaining variants (odds ratio 3.05–3.23), a stronger enrichment than for any other model in both species (2.31–2.43 for Evo 2 and 2.14–2.66 for the protein models) (Fig. S3A,B; Table S9). Among all coding SNVs, Evo 2 separated missense from synonymous variants slightly better than FunDLM (AUROC 0.617–0.618 versus 0.598–0.606), and both did so better than the NTv3 models (0.512–0.547). All four DNA models well separated variants causing premature stop codons from synonymous variants, with FunDLM slightly ahead in both species (AUROC 0.900–0.949, versus 0.894–0.942 for NTv3-650M and 0.881–0.933 for Evo 2) (Fig. S3C,D; Table S10). These results provide population-genetic support, independent of the protein models, that FunDLM scores reflect coding constraint in *Fusarium*.

Together, the model comparisons using yeast and *Fusarium* missense data indicate that FunDLM captures coding-sequence constraints that are also reflected in protein models and in population allele frequencies (Table S7). These comparisons show broad agreement between FunDLM and protein-based models.

### 2.4 FunDLM recognizes coding disruptions in yeast and a filamentous pathogen

To test whether the models recognize coding disruptions, we generated two classes of coding mutations: those disrupting start codons and those creating premature stop codons, in *S. cerevisiae* S288C and in the wheat blast isolate *P. oryzae* B71. The two species diverged roughly 500 million years ago [57]. We generated start codon mutations by replacing ATG with CTG, and randomly sampled substitutions that create a premature stop codon in the first exon. Synonymous variants from the same species served as controls (see Methods). The yeast strain S288C itself was included in the pre-training. The B71 genome was absent in the pre-training, although another *P. oryzae* isolate, 70-15, which belongs to the same species as B71 but is genetically distant, was included [58]. This experiment, therefore, tests models across distant fungal lineages and in an unseen fungal isolate.

All four FunDLM models assigned negative SI scores to the large majority of disruptions and separated them from synonymous controls in both species (Fig. 4A). Medium-1024bp achieved AUROCs of 0.931 and 0.859 for start codon mutations, and 0.977 and 0.966 for premature stop codons in yeast and B71, respectively. Only for yeast start codons, the Small-1024bp model was marginally higher (0.934). The clearest advantage over the generalist models was for start codon mutations, where Evo 2 reached 0.901 in yeast and 0.851 in B71 (AUROC differences 0.030, 95% CI 0.026-0.035, and 0.008, 0.005-0.011), and NTv3-650M reached 0.871 and 0.754. Premature stop codons were recognized almost equally well by FunDLM and all three generalist models (AUROC 0.945-0.977). Evo 2 matched FunDLM in yeast (0.977 for both) and was slightly higher in B71 (0.972 versus 0.966), with a higher AP in both species (Fig. 4B).

**Fig. 4.**
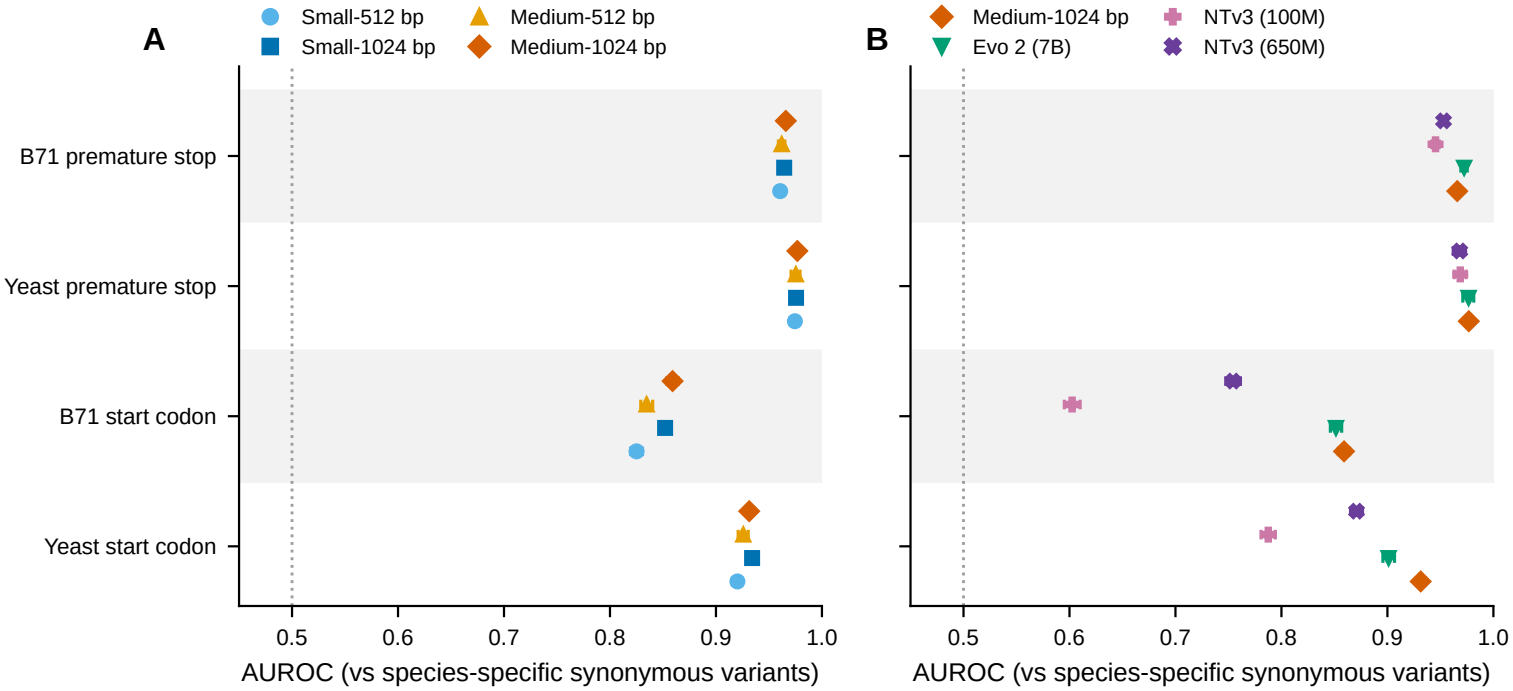
Zero-shot recognition of coding-sequence disruptions. AUROC for separating start-codon substitutions and first-exon premature stop codon from synonymous controls in yeast and B71. (**A**) The four FunDLM models. (**B**) Medium-1024bp and the generalist models, all scored on the same 1,024-bp windows. All models use the same variant sets: 5,974 yeast and 12,152 B71 start-codon substitutions, and 1,569 yeast and 6,566 B71 premature stop codons, against 9,982 yeast and 9,996 B71 controls. Error bars are 95% paired, class-stratified bootstrap intervals; the dotted line marks random ranking.

Because the yeast genome was part of the pre-training data and B71 shares its species with a pre-training genome, we repeated both tasks in three genomes from genera that were absent from the pre-training collection: *Heterobasidion irregulare* (Basidiomycota), *Clavispora lusitaniae* (Saccharomycotina), and *Halteromyces radiatus* (Mucoromycota) (see Methods). For start codon mutations, Medium-1024bp again had the highest AUROC in all three genomes (0.728, 0.895, and 0.901, respectively), ahead of Evo 2 (0.721, 0.872, and 0.895; every paired 95% interval of the difference excluded zero) and NTv3-650M (0.598–0.857). Premature stop codons were again recognized well by all models: FunDLM reached 0.911, 0.978, and 0.958, Evo 2 0.906, 0.980, and 0.968, and NTv3-650M 0.884–0.973 (Table S11). Start codon mutations were the hardest to recognize in *H. radiatus* across all models. These results indicate that FunDLM captures coding-sequence constraints in budding yeast, in a filamentous pathogen distantly related to yeast, and in genera absent from its pre-training data. Of the two disruption mutation types, FunDLM outperformed the generalist models only on start codon mutations, where its margin over Evo 2 was small but consistent; premature stop codons were recognized comparably by all models. Comparable improvements over generalist DNA models have been reported for plant-focused models, including PlantCaduceus and PlantCAD2 [22, 23]. Collectively, these findings suggest that pre-training on genomes from related species may help DNA models recognize patterns important for gene function in those species.

### 2.5 Fine-tuned FunDLM identifies supernumerary mini-chromosome sequences in held-out blast-fungus isolates

Blast fungi carry supernumerary mini-chromosomes, referred to as mini-chromosomes hereafter, that are relatively small, highly repetitive, gene-poor, and harbor effector genes [58–60]. Recognizing mini-chromosomal sequences from short context windows is a demanding test of whether a model represents repeat-rich compartments. A supervised baseline exists for this task in MiniC, a bidirectional long short-term memory (LSTM) trained on 99-bp reads from six blast-fungus genomes [33]. We fine-tuned FunDLM-Small-1024bp and FunDLM-Medium-1024bp with low-rank adapters (LoRA), which trains a small set of added parameters while keeping the pre-trained model fixed [61]. Both models used the same six genomes as MiniC for fine-tuning after removing sequences shared between the core and mini compartments (see Methods). The test set consisted of 162,080 unique, non-overlapping 1,024-bp windows from four additional (held-out) isolates that were used neither in pre-training nor in fine-tuning and represent different host-associated lineages: Br62, *Eleusine*; G239, *Lolium*; O-137, *Oryza*; JP37, *Setaria*. Only 4,551 windows (2.8%) were derived from mini-chromosomes.

The Small-1024bp model achieved an AP of 0.884, closely matching MiniC at 0.885 and exceeding the Medium-1024bp model at 0.866 (Fig. 5A; Table 2). This comparison used exactly the same windows, with MiniC probabilities averaged over ten non-overlapping 99-bp sequences per window. At the 0.5 threshold, 88.6% of the windows predicted to be mini-chromosomal by Small-1024bp were correct (precision 0.886), and 82.8% of the mini-chromosomal windows were recovered (recall 0.828). These positive-class measures are more informative than overall accuracy for such a rare class (only 2.8% of test windows come from mini-chromosomes), because a model that calls every window core would be 97.2% accurate but recover no mini-chromosome sequences [62]. FunDLM therefore achieved performance comparable to a task-specific classifier by adapting a reusable pre-trained foundation model.

**Fig. 5.**
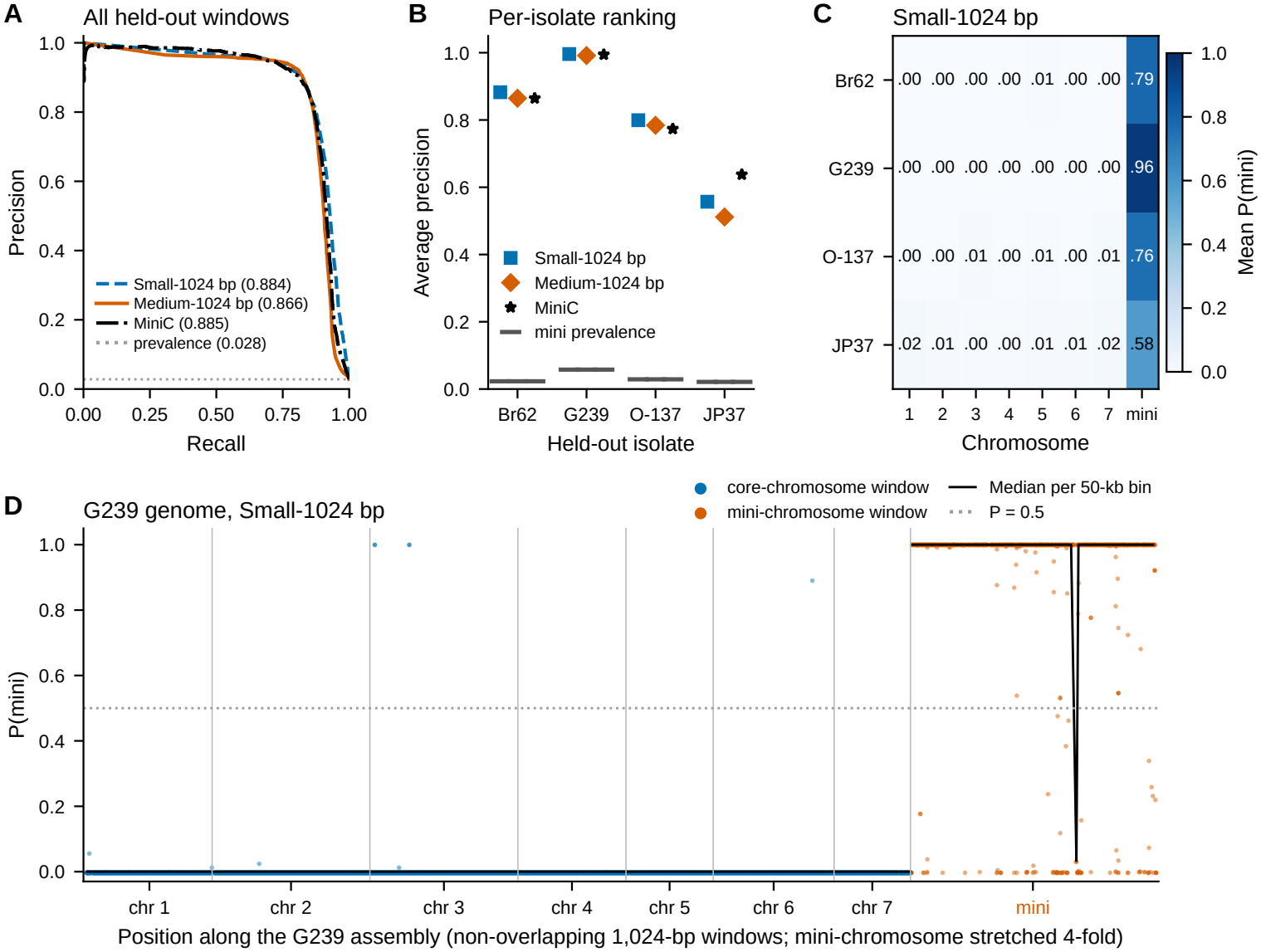
Mini-chromosome classification in four held-out isolates. (**A**) Precision-recall curves on 162,080 unique 1,024-bp windows including 4,551 mini-chromosomal windows. MiniC predictions are the mean probability of ten 99-bp reads per window. The dotted line is the mini-chromosome fraction (2.8%). (**B**) Average precision by isolate; gray dashes indicate each isolate’s mini-chromosome fraction. (**C**) Mean mini-chromosome probability from Small-1024bp by isolate and chromosome. (**D**) Window probabilities along G239; black lines connect medians of 50-kb bins. The mini-chromosome is orange and stretched fourfold horizontally for visibility.

**Table 2.** Mini-chromosome and centromere classification after fine-tuning. AUROC and average precision (AP) summarize rankings; precision and recall use classification probability of *>* 0.5. Mini-chromosome test: 162,080 windows, 2.8% positive. Br62 chromosome-6 test: 68,168 sampled windows, 48.7% positive. B71 scan: 43,753 windows, 1.5% positive. AP should be compared within each task because the positive fractions differ. Small and Medium denote the 1024-bp FunDLM models; MiniC uses the mean of ten read probabilities. The 6-mer model is a logistic regression on 6-mer frequencies; the homology baseline ranks windows by how much better they align with positive than with negative training sequences and provides no probabilities; the frozen probe is a logistic regression on embeddings of the unchanged FunDLM-Medium-1024bp model (see Methods). Bold marks the best value in each task.

| Task | Model | AUROC | AP | Precision | Recall | F1 |
|---|---|---|---|---|---|---|
| Mini-chromosome | FunDLM-Small-1024bp | 0.986 | 0.884 | 0.886 | 0.828 | 0.856 |
|  | FunDLM-Medium-1024bp | 0.967 | 0.866 | **0.909** | 0.817 | **0.860** |
|  | MiniC [33] | 0.978 | 0.885 | 0.877 | **0.835** | 0.856 |
|  | 6-mer logistic regression | 0.940 | 0.330 | 0.197 | 0.832 | 0.319 |
|  | Homology baseline | **0.995** | **0.900** | – | – | – |
| Centromere, Br62 chr6 | FunDLM-Small-1024bp | 0.904 | 0.916 | 0.874 | 0.750 | **0.808** |
|  | FunDLM-Medium-1024bp | 0.908 | 0.919 | **0.958** | 0.655 | 0.778 |
|  | Low-GC reference | 0.772 | 0.722 | – | – | – |
|  | 6-mer logistic regression | 0.798 | 0.835 | 0.726 | 0.749 | 0.737 |
|  | Homology baseline | **0.978** | **0.973** | – | – | – |
|  | Frozen FunDLM probe | 0.858 | 0.876 | 0.767 | **0.806** | 0.786 |
| Centromere, B71 scan | FunDLM-Small-1024bp | 0.975 | **0.843** | 0.168 | **0.954** | 0.285 |
|  | FunDLM-Medium-1024bp | 0.967 | 0.813 | **0.601** | 0.926 | **0.729** |
|  | 6-mer logistic regression | 0.963 | 0.427 | 0.088 | 0.937 | 0.160 |
|  | Homology baseline | **0.989** | 0.536 | – | – | – |
|  | Frozen FunDLM probe | 0.972 | 0.540 | 0.101 | 0.940 | 0.182 |

To ask how much of this performance requires a learned sequence model, we compared two simple baselines on the same windows (Table 2; see Methods). A logistic regression on 6-mer frequencies ranked windows reasonably well (AUROC 0.940) but had a low AP (0.330). A homology baseline, which ranks each test window by how much better it aligns to the mini-chromosomes than to the core chromosomes of the training genomes, reached an AP of 0.900, slightly above FunDLM and MiniC. Most test windows have a close relative in the training genomes. In total, 76% are at least 99.9% identical to training sequence over their best alignment, and the FunDLM adapters, MiniC, and the homology baseline all performed well on these windows (AP 0.973–0.990), whereas the 6-mer model did not (AP 0.366). On the 1,208 windows (0.7%) that aligned over less than half of their length, every method performed poorly (AP 0.26–0.30, against a mini-chromosome fraction of 17.8% in this group) (Table S12). The held-out-isolate test therefore mainly measures recognition of sequences related to the training isolates, and it does not show that FunDLM detects mini-chromosome sequence beyond what homology to known mini-chromosomes provides.

Performance varied substantially among isolates (Fig. 5B). The Small-1024bp model reached an AP of 0.883 in Br62, 0.996 in G239, and 0.799 in O-137, but only 0.557 in JP37. JP37 was also the most challenging isolate for Medium-1024bp and MiniC. JP37 belongs to a *P. oryzae* lineage that was not represented in pre-training or fine-tuning. Its lower performance may reflect mini-chromosome sequences specific to this lineage (Table S13). Chromosome-level probabilities and genome tracks, however, separated mini-chromosomal regions from core chromosomes, most clearly in G239 (Fig. 5C,D; Fig. S4).

### 2.6 Fine-tuned FunDLM discriminates CENP-A-defined centromeres beyond GC content

Centromeres are among the fastest-evolving genomic regions, and they are defined epigenetically, i.e., a centromere is marked by the centromere-specific histone CENP-A rather than by conserved DNA sequences [30]. Similar to mini-chromosomes, we fine-tuned Small-1024bp and Medium-1024bp models, each with a new LoRA adapter, to classify 1,024-bp context windows as centromeric or non-centromeric. Centromere positions were experimentally determined by CENP-A binding in three *Pyricularia* genomes: the published centromere annotation of *P. oryzae Oryzae*-lineage isolate Guy11 [30], and CENP-A CUT&Tag profiles that we generated for the *P. oryzae Eleusine* lineage isolate Br62 and for *Pyricularia pennisetigena* Br36 (see Methods). We withheld chromosome 6 of Br62 entirely from training because its centromere is less similar to the others (Fig. S5). This provided a test set of 68,168 windows containing 33,166 centromeric and 35,002 non-centromeric examples. The centromeric windows were tiled at 3-bp steps across the single, roughly 100-kb centromere of this chromosome (see Methods), so they overlap almost entirely, and window-level confidence intervals understate the uncertainty of this test. The genome-wide scan of an independent isolate described below is therefore a stronger test of centromere recognition.

Because *Pyricularia* centromeres have low GC content, we compared the models with a simple reference that ranks windows by GC content alone, without any training. Medium-1024bp reached AUROC 0.908 and AP 0.919, compared to 0.904 and 0.916 for the Small-1024bp model (Fig. 6A; Table 2). Both outperformed a simple reference that ranks windows by low GC-content alone (AUROC 0.772). At the 0.5 threshold, 95.8% of the centromere predictions of Medium-1024bp were correct, but it recovered only 65.5% of the centromeric windows; Small-1024bp recovered more of them (75.0%) at a lower precision (0.874). Centromeric windows with higher GC content were harder to recognize. For the Medium-1024bp model, the AUROC was 0.737 for windows with GC content *≥* 35%, compared to 0.946 for those with GC content *<* 35% (Fig. S6).

**Fig. 6.**
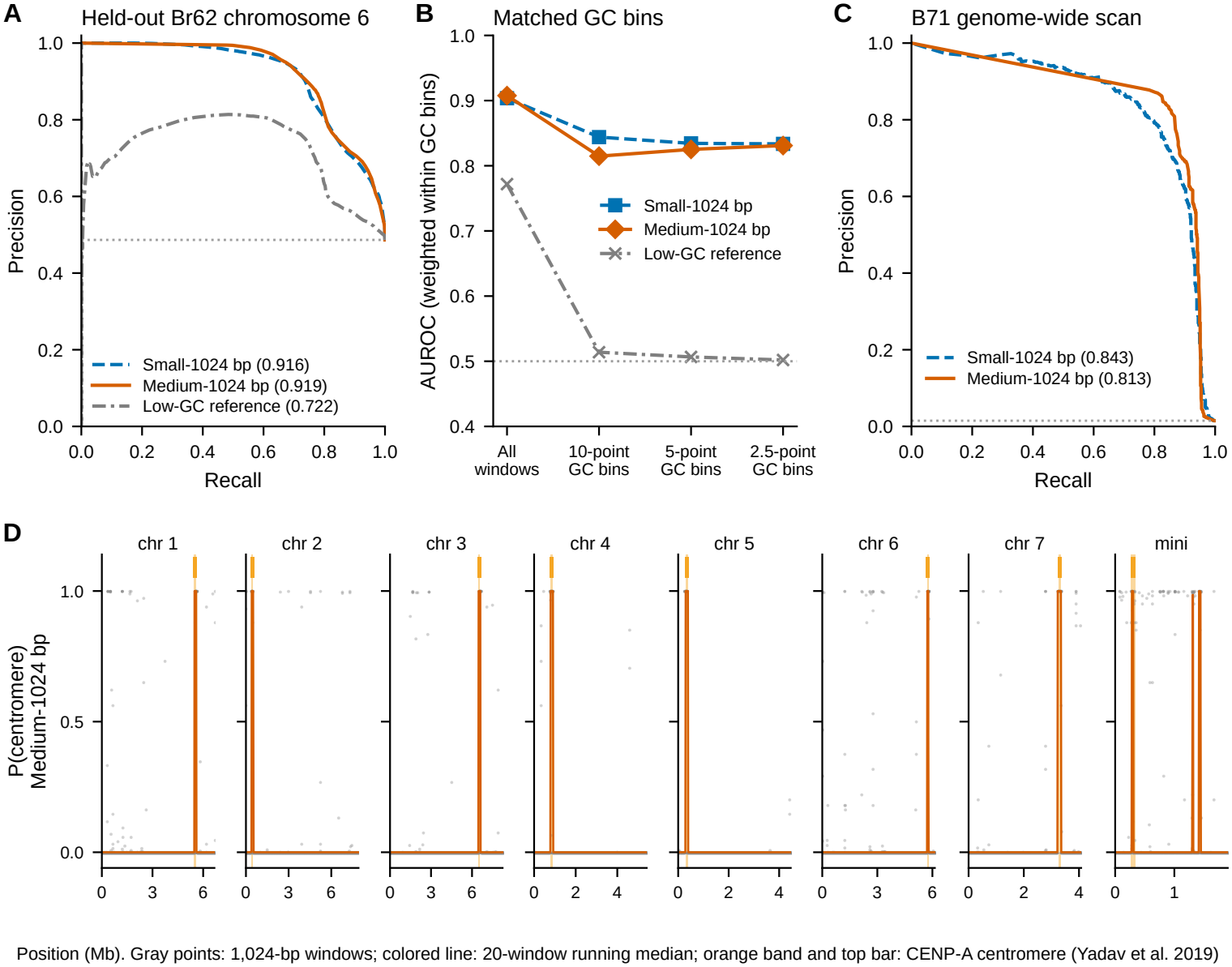
Centromere classification and genome-wide localization. (**A**) Precision-recall curves for two fine-tuned models and a reference that ranks windows by low GC content alone. The withheld Br62 chromosome-6 contains 68,168 windows. (**B**) AUROC before and after reweighting centromeric and non-centromeric windows to the same GC distribution, using bins of 10, 5, or 2.5 percentage points. (**C**) Precision-recall curves for 43,753 non-overlapping windows across B71Ref2, 1.5% centromeric. Dotted lines in A-C mark random-ranking references. (**D**) Medium-1024bp predictions along B71 chromosomes: gray points represent window probabilities; the colored line shows 20-window running median; orange band shows CENP-A-defined centromere [30]. Orange top bars are at least 3% of chromosome width for visibility.

To further test whether FunDLM uses signal beyond GC composition to identify centromeres, we compared each window only with windows of similar GC content. We grouped windows by GC content into 5-percentage-point bins and reweighted them to ensure that centromeric and non-centromeric windows had the same GC distribution. After this matching, the GC-content baseline performed no better than random ranking (AUROC 0.507, where 0.5 is random), whereas the Medium-1024bp and Small-1024bp models retained AUROCs of 0.825 and 0.834, respectively (Fig. 6B; Table S14). We repeated the matching with narrower (2.5-point) and wider (10-point) bins, and the qualitative results were unchanged (Medium AUROC 0.815–0.831; Small 0.834–0.844). FunDLM therefore recognizes centromeric sequence features that GC content alone cannot, while GC-associated features still contribute to its predictions. Homology to the training centromeres, however, explains much of the chromosome-6 result. The homology baseline ranked these windows better than either adapter (AUROC 0.978 and AP 0.973), whereas a 6-mer logistic regression (AUROC 0.798) and a logistic regression on embeddings of the frozen, unadapted Medium-1024bp model (0.858) were weaker than the adapters (Table 2).

A balanced, pre-sampled test set does not adequately assess whether the classifier can reliably identify centromeres across an entire genome. We therefore scored all 43,753 non-overlapping windows of the complete B71 genome assembly [58, 59], an isolate that was not used in pre-training and centromere fine-tuning. Only 650 windows (1.5%) fell within the eight CENP-A centromeres mapped independently in this isolate [30]. Both classifiers separated these windows from the rest of the genome. Small-1024bp achieved an AUROC of 0.975 and an AP of 0.843. Medium-1024bp achieved an

AUROC of 0.967 and an AP of 0.813 (Fig. 6C; Table 2). On every core chromosome, Medium-1024bp produced exactly one contiguous high-scoring region overlapping the CENP-A-defined centromere [30] (Fig. 6D). Small-1024bp also produced a region overlapping every annotated centromere, with boundaries within 11 kb on the core chromosomes, but it called 6.6% of the other core-chromosome windows centromeric (Medium-1024bp, 0.7%), which gave one to three high-scoring regions per core chromosome and a window-level precision of 0.168 (Fig. S7; Table S15). In this genome-wide setting, the baselines reached AUROCs similar to those of the adapters (0.963–0.989) but much lower AP (0.427–0.540), because they also scored many non-centromeric windows highly. At a 0.5 threshold, the 6-mer and frozen-embedding models produced 3 to 27 separate high-scoring regions per core chromosome. The adapters also had a higher AP than the homology baseline in every group of windows defined by their similarity to the training sequence, including the windows that aligned over less than half of their length (AP 0.40 and 0.34 for Small-1024bp and Medium-1024bp versus 0.03) (Table S12). For centromere localization in a new genome, fine-tuning therefore added information beyond sequence composition, frozen pre-trained features, and homology to the training centromeres.

The mini-chromosome of B71 revealed an important limitation of the models. Both models identified portions of the annotated centromeric region but also produced additional high-scoring regions outside the annotated interval, two for Medium-1024bp (Fig. 6D) and ten for Small-1024bp (Fig. S7; Tables S15 and S16). Mini-chromosomes are enriched in transposable elements and AT-rich sequences [58, 59], features that are also characteristic of *Pyricularia* centromeres. At the window level, the precision on the mini-chromosome was only 0.127 with the Small-1024bp model and 0.256 with the Medium-1024bp model compared with 0.168 and 0.601 genome-wide (Table 2), and the models recovered 78% and 48% of its centromeric windows. Thus, successful regional localization does not imply that every high-scoring window is functionally centromeric. Shared repeats with AT-rich sequences may contribute to the prediction, but their biological function requires experimental testing.

### 2.7 Fine-tuned FunDLM predicts genome-wide histone modification profiles

Histone modifications alter the interactions of DNA with nucleosomes and other regulatory proteins, and thereby define distinct chromatin states that underlie how the DNA is used [63, 64]. Trimethylation of histone H3 at lysine 4 (H3K4me3) is associated with actively transcribed genes, whereas trimethylation at lysines 27 (H3K27me3) and 9 (H3K9me3) marks facultative and constitutive heterochromatin, respectively [65]. Genome-wide histone modification data are generally determined by chromatin immunoprecipitation-sequencing (ChIP-seq) or by *in situ* cleavage assays (e.g., CUT&RUN), but such data remain sparse across the fungal tree of life and require specific expertise to generate. We therefore tested whether FunDLM can predict genome-wide histone modification domains from DNA sequence alone by fine-tuning FunDLM-Medium-1024bp on ChIP-seq peaks. We used publicly available ChIP-seq data from four rice-infecting [66, 67] and one wheat-infecting [68] *P. oryzae* isolates. The adapters were trained on ChIP-seq peak intervals of the three marks from four of the genomes and evaluated on the fifth isolate, O-137, which was excluded from both pre-training and fine-tuning (see Methods). We compared two fine-tuning strategies. The single-mark strategy trains a separate adapter for each mark, and the multi-label strategy trains one shared adapter with three independent binary outputs, one per mark. The multi-label adapter is thus a multi-task model that answers three peak-versus-non-peak questions at once, rather than a single classifier over all combinations of marks.

On the held-out test windows, the single-mark adapters discriminated peak from non-peak windows effectively, with AUROCs of 0.996 for H3K4me3, 0.985 for H3K27me3, and 0.964 for H3K9me3 (Fig. 7A; Table S13). A logistic regression on 6-mer frequencies was much weaker than the adapters for H3K4me3 and H3K27me3 (test-window AP 0.839 and 0.827 versus 0.995 and 0.975). For H3K9me3, however, the 6-mer model was nearly as good as the adapter on the test windows (AP 0.962 versus 0.967), and across the whole genome it ranked the windows slightly better than the adapter (AP 0.576 versus 0.538) (Table S17). The two strategies were trained and tested on different window sets, because each single-mark dataset tiles the peaks of its own mark, whereas the multi-label dataset needs windows that can be labeled for every measured mark at once and therefore uses a different labeling rule (see Methods). We therefore compared them on the windows common to both test sets. On these windows, the multi-label adapter performed as well as the single-mark adapters, with differences in average precision of at most 0.001 (Fig. 7C; Note S3). On the test windows, a single shared adapter therefore predicted all three marks as well as separate adapters.

**Fig. 7.**
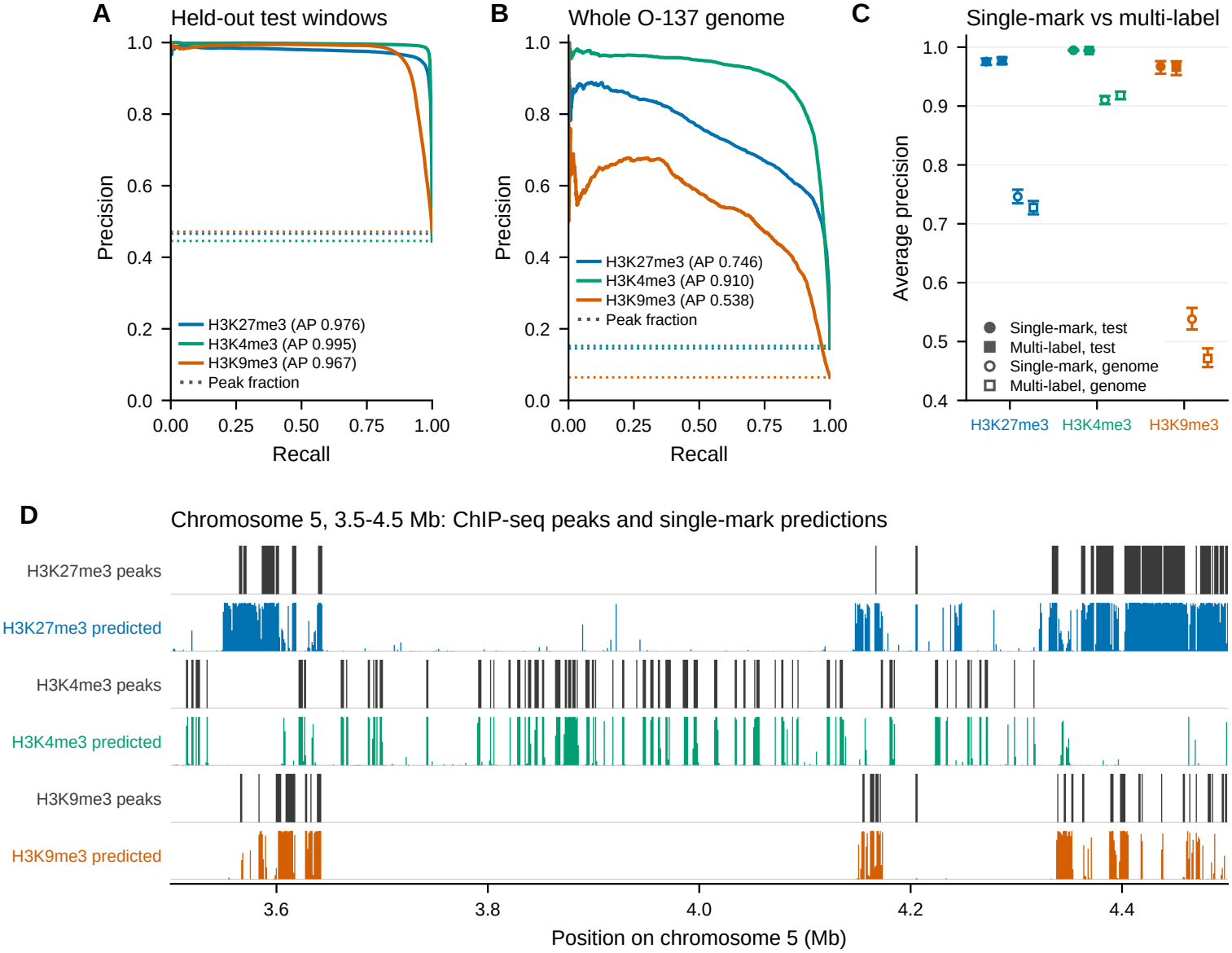
Histone-mark prediction in the held-out O-137 isolate. (**A**) Precision-recall curves of the single-mark adapters on held-out test windows. (**B**) The same adapters on all 43,159 windows of the O-137 genome. Dotted lines show the proportion of peak windows for each mark, which is the expected AP of a random classifier. (**C**) AP of both adapters on held-out test windows shared by both test sets (test, filled markers) and on all windows of the O-137 genome (genome, open markers); circles, single-mark adapters; squares, multi-label adapter; bars, 95% intervals (some are smaller than the markers). (**D**) A 1-Mb region of chromosome 5 at window resolution: gray tracks mark ChIP-seq peak windows and colored tracks show single-mark probabilities. The region was chosen because its per-mark AUROCs are close to the genome-wide values. Both strategies fine-tune FunDLM-Medium-1024bp (Table S13; Note S3).

Because the test windows were sampled around peaks, peak windows were overrepresented in the test sets (44–47% of windows) relative to the genome (6–15%). To evaluate performance under genome-wide conditions, we scored all 43,159 nonoverlapping 1,024-bp windows of the O-137 genome. Discrimination remained high (AUROC 0.94–0.98 for the single-mark adapters), but precision decreased because peak windows were less frequent (Fig. 7B,C). The decrease was largest for H3K9me3, which covers only 6.4% of the scanned windows; its average precision fell from 0.97 on the test windows to 0.54 genome-wide. Across the genome, the multi-label adapter predicted H3K4me3 windows as well as the single-mark adapter (AP 0.918 versus 0.910) and H3K27me3 windows at a similar level (0.727 versus 0.746), but it performed worse than the single-mark adapter for H3K9me3 windows (0.471 versus 0.538) (Fig. 7C). Predicted probabilities followed the ChIP-seq profiles of H3K27me3 and H3K9me3 along every core chromosome (AUROC 0.93-0.98 per chromosome) and captured most of the narrower H3K4me3 peaks (Fig. 7D; Fig. S8; Table S13). Histone-mark prediction was weaker on the mini-chromosome (AUROC 0.64 for H3K27me3 and 0.72 for H3K9me3), where 54% of the windows have too little whole-genome read coverage for peaks to be called and were, therefore, counted as unmarked (see Methods).

Because the five isolates belong to one species, most O-137 test windows have a homologous locus in the training isolates (92-98% of the core-chromosome test windows align to a labeled window of a training isolate over at least 900 of their 1,024 bp). Copying the mean histone modification label of these homologous windows, without any model, gave AUROCs of 0.978 and 0.995 for H3K27me3 and H3K4me3 on the core chromosomes, close to those of the adapters on the same windows (0.987 and 0.996), but only 0.924 for H3K9me3, against 0.974 for its adapter. The isolate-held-out test therefore mainly measures transfer between closely related genomes, particularly for H3K27me3 and H3K4me3. For a stricter test, we held out each of the seven core chromosomes from all five isolates at once, trained one adapter per chromosome and mark on the remaining sequence, and thus tested every core-chromosome window once (see Methods). On chromosomes absent from every training isolate, H3K4me3 and H3K9me3 remained well predicted (AUROC 0.964 and 0.963, pooled over isolates), although H3K9me3 varied among isolates (0.900–0.992), whereas H3K27me3 decreased to 0.910, with similar values on every chromosome (0.896-0.937) and in every isolate (0.902-0.917) (Table S18; Fig. S9). The genome-wide O-137 scan showed the same pattern. On the core chromosomes, AP fell from 0.776 to 0.490 for H3K27me3 and from 0.916 to 0.802 for H3K4me3, but was unchanged for H3K9me3 (0.567 and 0.566). H3K4me3 is thus largely predictable from local sequence and H3K9me3 from repeat composition, as the 6-mer result also suggests, whereas much of the H3K27me3 signal in the isolate test comes from sequence shared with related isolates rather than from the 1,024-bp window alone.

These results show that FunDLM adapters predict histone modification profiles in a new isolate of a species for which ChIP-seq data from related isolates are available, and, for H3K4me3 and H3K9me3, also in sequence absent from every training isolate.

The lower genome-wide precision, however, indicates that the default threshold of 0.5 overestimates the extent of each mark in a complete genome.

## 3 Discussion

### FunDLM is valuable for zero-shot prediction and fine-tuning across fungus-specific tasks

FunDLM fills the gap between DNA language models trained on plants [21, 23] or across the tree of life [14, 17] and the previous fungal models, which were trained on restricted sequences or for specialized tasks [33–36]. The model training and testing presented here provide three main findings. First, fungus-specific pre-training on 14 Gb of sequence yielded zero-shot variant rankings comparable to those of Evo 2, a generalist model with about 15 times more parameters that was trained on roughly 19 times more nucleotides. Matching a model of that size is useful in practice, because a smaller model requires fewer computational resources to run and fine-tune. Both models were tested on the same 1,024-bp windows. FunDLM ranked curated yeast missense variants slightly better than Evo 2, and the two performed equally well on yeast population variants and premature stop codons. FunDLM recognized start codon mutations better in yeast, in the filamentous pathogen B71, whose lineage diverged from budding yeast roughly 500 million years ago [57], and in all three fungal genera absent from pre-training. In *Fusarium*, population-level variant analysis provided additional evidence. Among the nine DNA and protein models, the variants that FunDLM ranked as most deleterious were the most strongly enriched for rare alleles, although Evo 2 matched or exceeded it in the overall correlation between score and allele frequency. Together, these observations suggest that training on fungal genomes can help models learn useful features for fungal genomic tasks. In budding yeast, the Shorkie language model likewise predicted gene expression better when it was pre-trained on 165 genomes of the budding-yeast clade than on 1,341 genomes spanning the kingdom [36]. A model trained on close relatives of the target species can therefore outperform one trained on a broader set of genomes, and how broadly the training genomes should be sampled may depend on the task.

Second, among the four FunDLM models, those trained with 1,024-bp windows ranked variants better than those trained with 512-bp windows. The 1,024-bp models kept this advantage even when they were given only 512 bp at testing, whereas providing a longer window to the 512-bp model helped only one of them. The advantage therefore comes from how the models were trained rather than from the extra sequence available when a variant is scored. Because the 1,024-bp models were also trained on more nucleotides, this advantage may reflect both the training budget and the training window length.

Third, parameter-efficient adaptation (e.g., LoRA fine-tuning) transferred the representations to chromosome-architecture and epigenetic-state tasks. The fine-tuned models matched a task-specific supervised model for mini-chromosome detection, localized centromeres in an independent genome, and recognized three histone marks in a held-out isolate with a single multi-label adapter. Simple baselines show where this adaptation adds value. A homology baseline using the training genomes performed as well as or better than the adapters for mini-chromosome prediction and the withheld centromere. A 6-mer composition baseline matched the performance of the adapters for H3K9me3 prediction. In the genome-wide centromere scan, however, the fine-tuned Medium-1024bp model was the only method that both ranked centromeric windows with a high AP and predicted exactly one centromeric region on each core chromosome. Two results show that the adapters generalize beyond sequences closely related to their training data. In the B71 scan, both adapters kept a higher AP than the homology baseline in every group of windows, including those that aligned to the training sequences over less than half of their length. On chromosomes withheld from every training isolate, H3K4me3 and H3K9me3 remained well predicted (AUROC 0.964 and 0.963), whereas H3K27me3 transferred less well (0.910) (Fig. S9). These examples demonstrate the value of FunDLM in annotating genomic and epigenomic features, enabling genome-wide predictions in uncharacterized genomes for further biological hypotheses.

The centromere analysis illustrates why composition controls matter for repeat-rich fungal regions. GC content alone ranks *Pyricularia* centromeres surprisingly well (AUROC 0.77), and the fine-tuned models were least accurate for windows with GC content of at least 35%, where GC content alone does not separate centromeric windows from other windows. Yet within narrow GC bins the models retained substantial discrimination while the GC reference fell to chance. In the genome-wide B71 scan, the Medium adapter recovered the annotated centromere of every core chromosome as its single high-scoring region, with both adapters reaching AUROCs of about 0.97. In that scan, the adapters outperformed homology to the training centromeres, even for windows with little similarity to them, suggesting that they learned centromere-associated features rather than merely recalling related sequences. Whether the additional signal reflects centromere-associated repeat families, sequence motifs, or the arrangement of such elements along the DNA remains to be dissected, for example, by attribution analyses of the fine-tuned models.

For mini-chromosomes, both fine-tuned models performed close to MiniC, a bidirectional LSTM model [33], but copying the label of the most similar training sequence also performed well, and windows without close homologs in the training genomes were difficult for all methods. Mini-chromosome detection in related isolates is therefore largely a matter of recognizing known sequences, and a stronger test would use isolates from lineages that carry unrelated mini-chromosomes. Neither model size was better across all fine-tuning tasks. Small-1024bp ranked windows at least as well as Medium-1024bp in the mini-chromosome test and in the centromere scan, but its centromere scan contained more false-positive regions. We release all four models so that users can choose according to the task and their computing resources.

The epigenome provides a critical layer of information alongside the DNA sequence and contributes to diverse fungal phenotypes, including pathogenicity [66, 69, 70], genome stability [71–73], growth and development [74, 75], and drug resistance [76, 77]. Many fungal biologists therefore want to know how the epigenome affects the trait they study but lack the expertise or funding to collect genome-wide data in their system.

Here we provide evidence that FunDLM, fine-tuned on a modest set of histone modification ChIP-seq data, can be used to predict histone modifications in new, related strains. All three marks could be predicted in an isolate absent from pre-training and fine-tuning, and a single multi-label adapter performed as well as mark-specific adapters on the test windows, although across the whole genome it ranked H3K9me3 windows less well. The multi-label adapter is more convenient because it predicts several marks in a single run. Because the isolates were from the same species, their genomes are closely related. Our control experiments showed that histone-mark labels copied between homologous windows of the training isolates gave results very similar to the FunDLM predictions for H3K27me3 and H3K4me3. When the same whole chromosomes (e.g., chromosome 5) were withheld from every isolate, however, H3K4me3 and H3K9me3 prediction transferred to the unseen sequences with little loss, whereas H3K27me3 prediction decreased the most. H3K27me3 domains may therefore depend on features beyond the local sequence, such as longer-range context or position in the genome, that a 1,024-bp window cannot capture. Future tests of histone modification prediction should include longer DNA context and assess predictions across more distantly related lineages. Among the three marks, H3K9me3, a heterochromatin mark typically located in repetitive sequences [78–80], was the most difficult mark. A 6-mer model that serves as a relatively simple sequence-based baseline performed as well as the adapter for this mark, suggesting that sequence composition explains much of its performance. At the default 0.5 threshold, the models also predicted histone marks in regions where no ChIP-seq peaks were detected, but this result is confounded because many such regions had too little read coverage to detect peaks and were also counted as negative. These results also indicate that FunDLM could provide informative epigenomic prediction in genomic regions that are intractable with traditional approaches.

### Limitations remain in the current model evaluation

Several limitations should be considered when interpreting our model evaluation results. First, the variant benchmarks rely on indirect labels. In the yeast benchmark, a variant with a recorded phenotype is not necessarily harmful, and a synonymous variant is not necessarily neutral [46–48]. Agreement with protein language models and the rarity of an allele in a population are also only indirect evidence that a variant is damaging, and an SI score may partly reflect a general preference of the model for the reference allele [20]. We also used the yeast benchmark to choose the repeat-filtering strategy, so it is not fully independent of model development. Both *Fusarium* reference genomes were part of the pre-training data, so the *Fusarium* analyses do not reflect how FunDLM performs on species it has not seen. In addition, the models were tested only on single-nucleotide substitutions, and insertions, deletions, and structural variants remain outside this study.

Second, the evaluation covers only a small part of the fungal kingdom. The variant tests were run in *S. cerevisiae*, *P. oryzae*, and two *Fusarium* species, all of them ascomycetes, and only the start- and stop-codon tests included a basidiomycete and a mucoromycete. All three fine-tuning tasks used *Pyricularia*.

Third, the comparison with Evo 2 and NTv3 is not a controlled experiment. These models differ from FunDLM in training data, architecture, and the way a variant is scored, and we did not tune the scoring of the external models. Additional exploration could better understand the potential of each model. Each FunDLM model and each adapter was trained once, so we cannot say how much of the difference between two models, for example between Small and Medium or between the 512-bp and 1,024-bp models, would remain if training were repeated.

### FunDLM and fine-tuned models could be further improved

The pre-training collection is uneven. Phyla other than Ascomycota and Basidiomycota contribute 11 of the 426 assemblies, and 149 of the 217 genera are represented by a single assembly (Fig. 1B; Table S2). In future model development, pre-training can be extended by adding unrepresented fungal genomes. As of October 18, 2026, a total of 5,595 reference fungal genomes were available in GeneBank, providing an opportunity to assemble a larger and less biased genome collection for pre-training. An effective genome selection strategy must be developed to optimize inputs for pre-training.

The current FunDLM models process input sequences of up to 1,024 bp, limiting their ability to capture genomic features and regulatory interactions that depend on longer sequence contexts. Extending the context window would enable the models to learn broader genomic relationships, including gene structures, interactions among regulatory elements, and sequence dependencies spanning multiple functional regions [14, 81, 82]. Longer-context models could potentially improve genome annotation, specifically for identifying genes, delineating gene boundaries, and characterizing complex genomic features [14, 17, 83]. In addition, they could facilitate the analysis of distal regulatory elements and their potential effects on gene expression by capturing sequence information beyond proximal promoter regions.

Finally, the fine-tuned models were tested on few genomes, all closely related to the training genomes. For mini-chromosomes, the withheld centromere, and two of the three histone marks, a homology-based baseline performed about as well as the models or better. Windows from the same chromosome are not independent, so the confidence intervals for these tests reflect the windows sampled rather than the performance expected in other genomes. To mitigate potential data leakage, the mini-chromosome test evaluation uses four independent isolates, the centromere evaluation includes one withheld chromosome that is distinct from other centromeres and one withheld genome, and the histone-mark evaluation dataset comprises one held-out isolate and individual chromosomes withheld from five closely related isolates. Even so, sequence dependence remains due to sequence homology among genomes or repetitive sequences. Addressing this limitation may require broader and more phylogenetically diverse training and validation datasets spanning multiple fungal species, particularly for general genomic prediction tasks such as centromere and histone-mark identification.

## 4 Conclusions

FunDLM is an open family of fungal DNA foundation models pre-trained on 426 chromosome- or complete-level fungal assemblies with a bidirectional, reverse-complement-equivariant state-space architecture. FunDLM well separates functional from control variants zero-shot in budding yeast, in a filamentous plant pathogen, and in genera absent from pre-training, performing on par with or better than much larger generalist models on the same variants. Parameter-efficient fine-tuning of FunDLM transfers its representations to recognize supernumerary mini-chromosomes, centromeres, and histone-mark regions in isolates and chromosomes unseen by the model. Together with the released pre-training dataset, code, and benchmarks, FunDLM provides a reusable substrate for sequence-based discovery in fungal genomics.

## 5 Methods

### 5.1 Pre-training data

Fungal reference assemblies at the chromosome or complete-genome level were downloaded from GenBank with the NCBI Datasets command-line tool (`datasets download genome taxon fungi --reference --assembly-level chromosome, complete --assembly-version latest`) on 25 September 2025, yielding 428 assemblies. The two assemblies exceeding 1 Gb (GCA_023105745.2, *Austropuccinia psidii*, 1.07 Gb; GCA_025617555.3, *Puccinia polysora*, 1.71 Gb) were removed to avoid dominance of individual genomes, leaving 426 assemblies totaling 14,314,769,113 bp (Table S2). The *P. oryzae* 70-15 (GCF_000002495.2) and *P. pennisetigena* Br36 (GCF_004337985.1) references are part of the collection. The genomes of the B71, Br62, G239, O-137, and JP37 isolates used for the evaluation are not included in the pre-training collection.

#### Species tree

We searched all 426 pre-training assemblies (Fig. 1B). Each assembly was searched for the 1,122 conserved single-copy genes in the fungi_odb12 dataset using BUSCO v6.1 in genome mode with MetaEuk [84, 85]. Median BUSCO completeness across all assemblies was 95.5%. A separate homology screen required at least 50% amino acid identity and at least 20 amino acid matches. It identified 16–21 fungal BUSCO homologs in each of the seven Microsporidia assemblies, compared with at least 147 in each of the other 419 assemblies. We therefore excluded the seven Microsporidia from tree inference.

BUSCO_phylogenomics (https://github.com/jamiemcg/BUSCO_phylogenomics) aligned the BUSCO protein sequences with MAFFT and trimmed the alignments with trimAl [86, 87]. After removing the seven assemblies from the alignments, we retained 527 genes that BUSCO called complete and single-copy in at least 390 of the 419 remaining assemblies. This cutoff kept at least five genes per assembly. We removed columns containing only gaps or unknown residues and concatenated the alignments, representing missing genes with gaps. From the resulting 228,159 amino acid positions, IQ-TREE 3.1.4 inferred an unrooted maximum-likelihood tree using its fast search [88]. Each gene had its own LG+F+G4 partition and evolutionary rate but shared the same tree and proportional branch lengths [89, 90]. We assessed branch support with the SH-like approximate likelihood ratio test (SH-aLRT) using 1,000 resampling replicates [91]. For display, we rooted the tree on the branch separating the four Mucoromycota, Mortierellomycota, and Glomeromycota assemblies from Ascomycota and Basidiomycota, and collapsed clades belonging to the same NCBI class (Fig. 1B).

### 5.2 Repeat annotation, window extraction, and repeat filtering

Repeats were annotated *de novo* in every genome with EDTA v2.2.0 [38]. The per-genome libraries were concatenated and clustered with CD-HIT-EST v4.8.1 [39, 40] (`-c 0.95 -s 0.95 -g 1`) into a non-redundant pan-fungal library of 64,477 sequences, which was used to soft-mask each genome with RepeatMasker v4.1.2-p1 [92]. A pan-fungal library was preferred over per-species masking so that every window is masked against the same reference set and so that low-copy families that recur across the kingdom are represented. Soft-masked genomes were tiled with BEDTools [93] into windows of length *L* (512 or 1,024 bp) with step *L/*2; only windows of exact length *L* consisting solely of A, C, G, and T were kept. For every genome, exact counts of all 15-mers were computed, and each window was assigned a repeat index equal to the median count of its constituent 15-mers within its own genome. Windows that were entirely repeat-masked and windows with a repeat index above 5 were removed, and the remaining windows were shuffled and split 90/5/5 into training, validation, and test partitions (512 bp: 38,978,633/2,165,479/2,165,481 windows; 1,024 bp: 20,386,917/1,132,606/1,132,608 windows; 19.96 Gb and 20.88 Gb, respectively). Soft-masked positions that survived filtering were not down-weighted in the loss. Because neighboring windows overlap by half, the validation and test partitions are not independent of the training windows; they were used only to monitor the masked-language-modeling loss, and generalization was assessed with the downstream benchmarks.

We compared filtering rules using smaller proxy models on the yeast missense benchmark. The repeat-index cutoffs of 5 and 10 gave similar performance, with the 5 cutoff having a slightly higher AP. We, therefore, selected the cutoff of 5 (Note S1).

### 5.3 Model architecture and pre-training

FunDLM uses the Caduceus architecture [41] implemented in Hugging Face Transformers [94] with Mamba-2 selective state-space blocks [43] in place of the original Mamba block [42], as in PlantCAD2 [23]. These blocks process sequences through an evolving internal state rather than a full matrix of attention weights. All models have a width of 768, a convolution width of 4, RMSNorm pre-normalization [95], and a single-nucleotide tokenizer with a vocabulary size of 8. The small model uses 24 layers, a state dimension of 64, and an expansion factor of 2; the medium model uses 64 layers, a state dimension of 128, and an expansion factor of 4.

Bidirectionality combines forward- and reverse-sequence processing. Reverse-complement parameter sharing links two strand representations, and the released models also tie the input and output projections of the forward and reverse directions [41]. Counting each stored parameter once yields 88M parameters for Small and 471M for Medium; counting the tied projections separately for each direction yields 176M and 938M, respectively (Table 1).

Models were pre-trained from scratch with the BERT masked-language-modeling objective [10]: 15% of positions were selected, of which 80% were replaced by the mask token, 10% by a random nucleotide, and 10% left unchanged, and cross-entropy was computed at the selected positions. All runs used AdamW (*β*_1_ = 0.9, *β*_2_ = 0.999, *ɛ* = 10*^−^*^8^), a peak learning rate of 2 × 10*^−^*^4^ with linear warm-up of 30,000 steps followed by cosine decay, weight decay 10*^−^*^5^, gradient clipping at 1.0, and seed 32.

The Medium-512bp and Medium-1024bp models were trained for 240,000 steps with an effective batch size of 512 (per-GPU batch size of 8 and gradient accumulation steps of 8) on eight NVIDIA A100 80 GB GPUs. The Small-1024bp model was trained on one NVIDIA B200 180 GB GPU with an effective batch size of 512 (batch size of 16 and gradient accumulation steps of 32). The Small-512bp model was trained on one NVIDIA GeForce RTX 4080 GPU with a batch size of 512 (batch size of 8 and gradient accumulation steps of 64).

### 5.4 Zero-shot variant benchmarks

#### Scoring

For FunDLM and NTv3, we masked the nucleotide at the variant position. Each model then predicted the probability of A, C, G, and T at that position. We calculated the variant score as the log-likelihood ratio (LLR):

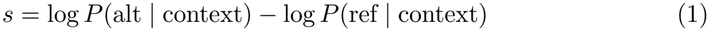

where alt and ref denote the alternate and reference nucleotides. Negative scores indicate that the model prefers the reference allele; we used *−s* for AUROC and AP so that stronger reference preference ranks toward the positive class. Windows were 512 or 1,024 bp long, with 255 or 511 bp upstream of the variant. Repeated chromosome/position/reference/alternate entries were collapsed, and their scores were averaged.

#### Yeast missense and synonymous variants

Single-nucleotide substitutions in annotated genes of the *S. cerevisiae* S288C (R64) were enumerated and annotated with SnpEff 5.0e [96]. We matched missense substitutions to curated mutant alleles from the *Saccharomyces* Genome Database literature archive (http://sgd-archive.yeastgenome.org/curation/literature; accessed 14 February 2026) by gene identifier and amino-acid substitution. The 5,561 unique matches were checked against the S288C R64-5-1 spliced coding sequence, accounting for strand, phase, and the mitochondrial genetic code. We excluded 19 mismatches and 16 variants outside the curated gene’s coding sequence, leaving 5,526 variants across 1,256 proteins (5,490 nuclear and 36 mitochondrial).

Synonymous controls were randomly sampled from the SnpEff annotation and deduplicated. Of the 9,996 sampled controls, eight failed the mitochondrial-code check, two overlapped the missense variants, and four lacked a complete 1,024-bp window near a chromosome end. The final comparison retained the 9,982 controls and 5,526 missense variants scored by all seven DNA models. This identical cohort was used for comparisons among the FunDLM models, comparisons with external models, the context experiment, and proxy-model evaluation. Variants lacking sufficient sequence near chromosome ends were excluded; a variant missing from any model was removed for all models.

#### Coding-sequence disruptions

For *S. cerevisiae* S288C and *P. oryzae* B71 (B71Ref2, GCA_004785725.2 [58, 59]), the first base of every annotated ATG start codon was mutated (A*→*C on the forward strand, T*→*G on the reverse strand), giving 6,026 yeast and 12,375 B71 sites; after removing one site per species that was not a valid annotated start codon and collapsing duplicates, 5,975 yeast and 12,152 B71 sites remained, of which 5,974 yeast sites had a complete 1,024-bp window and were scored by all seven models. For variants causing premature stop codons, 10,000 SnpEff stop_gained variants per species were randomly sampled with a fixed seed. We retained only variants that create a premature stop codon in the first coding exon of the transcript, resulting in 6,566 unique B71 variants. For yeast, we sampled premature-stop variants separately for the 512-bp and 1,024-bp windows. We retained the 1,569 variants present in both sets and scored them by all models. We used synonymous variants from the same species as controls: 9,982 for yeast and 9,996 for B71. Each task used the same variants across all models (Table S3).

#### External models

Evo 2 7B [17] scored the same 1,024-bp windows as FunDLM, with 511 bp upstream and 512 bp downstream of the variant. Because Evo 2 is a causal model, the log-likelihood of a window is the sum, over its positions, of the log-probability of each base given the bases before it. The variant LLR score was the log-likelihood of the window carrying the alternate base minus that of the reference window; the positions before the variant are identical in the two windows and cancel, so the score combines the probability of the variant base with that of the 512 downstream bases. This sequence-likelihood score follows the variant-effect scoring of the Evo 2 study. Evo 2 was run with the released 7B weights on NVIDIA B200 GPUs. NTv3-100M and NTv3-650M pre-trained encoders [14] were run with the official PyTorch weights on 1,024-bp windows with the variant base masked and float32 softmax.

#### Gene-restricted controls

For the check of gene composition, the synonymous controls were restricted to those in genes that carry at least one curated missense variant (2,914 controls in 998 genes), and all models were evaluated on these controls with the full missense set.

#### Yeast population variants

Biallelic single-nucleotide variants of the 1,011 *S. cerevisiae* isolates [49] were taken from the published genotype matrix (http://1002genomes.u-strasbg.fr/files/1011Matrix.gvcf.gz) on the S288C reference and matched to the SnpEff annotation of every possible coding substitution used above. We kept sites with at least 1,000 called alleles at which the non-reference allele was the minor allele, defined rare variants as those with an allele count of 1 or 2, and common variants as those with an allele frequency of at least 5%, and randomly sampled 5,000 variants per consequence (missense or synonymous) and frequency class (seed 42; 4,999 for rare synonymous variants). All DNA models scored the same 1,024-bp windows with the protocols above, and ESM1v scores were computed for the encoded amino-acid changes as for the curated benchmark. Rare variants were treated as the positive class.

#### Genera absent from pre-training

Reference genomes and annotations of *Heterobasidion irregulare* (GCF_000320585.1), *Clavispora lusitaniae* (GCF_014636115.1), and *Halteromyces radiatus* (GCF_025201355.1) were downloaded from NCBI; none of the three genera is represented in the pre-training collection. Start codon mutations, first-exon premature stop codons (10,000 sampled SnpEff `stop_gained` variants), and 10,000 sampled synonymous controls were generated with the same tools as for yeast and B71, and every window was checked against the genome sequence.

#### Inference-time context ablation

The four models were trained separately. The 512- and 1,024-bp models used different window sets from the same genomes, and the runs differed in the number of nucleotides seen and in hardware, because they were trained at different times on the computing resources available (Table 1). To ask whether the higher performance of the 1,024-bp models reflects these differences in training or the longer inputs, each FunDLM model was additionally scored at the other context length on the same missense and synonymous variants, that is, the 1,024-bp models on the central 512 bp of each window and the 512-bp models on 1,024-bp windows (the input extended by 256 bp in each direction), using the same masked protocol; the state-space architecture accepts either length without positional embeddings.

#### Evaluation metrics and statistics

For each benchmark, variants were ranked by their scores from the most to the least negative, and the benchmark annotations defined positives and controls. AUROC measures how often a randomly selected positive case is ranked higher than a randomly selected control. If both are ranked equally, it counts as half a correct ranking. An AUROC of 0.5 indicates random guessing, while an AUROC of 1 indicates perfect separation between the two groups. It was calculated using the Mann-Whitney statistic. AP measures how well a method ranks positive cases near the top of the list. It summarizes the proportion of positive cases among the highest-ranked results as more results are included. AP is calculated by averaging the precision values at the positions where positive cases appear, with cases that have the same score considered together. AP was computed with `scikit-learn`’s `average_precision_score`. Because the expected AP of a random ranking equals the proportion of positive classes (0.356 for the yeast missense benchmark), we report this proportion alongside the AP [62]. Confidence intervals used 2,000 bootstrap samples: variants were sampled with replacement within each class, and the same draw was used for every model. This paired procedure preserves the shared-variant basis of model differences. Reported 95% intervals are the 2.5*^th^* and 97.5*^th^* percentiles.

For the composition checks, variants were grouped by substitution type (for example, A-to-G) or by chromosome and substitution type. Within each group, every missense variant was weighted by one divided by the number of missense variants in that group, and every control by one divided by the number of controls in that group. Each group then carries the same total weight in both classes, so the weighted AUROC compares missense variants and controls with identical group composition; groups that contained only one class were omitted. To account for variants clustered within chromosomes, we also resampled the 17 yeast chromosomes with replacement 2,000 times (Fig. S1).

### 5.5 DNA-protein score comparisons

#### Yeast

The comparison used the same 5,526 validated missense variants across 1,256 proteins. DNA and protein scores were matched by chromosome, position, reference, and alternate allele. ESM1b [51], ESM1v [50], ESM2 [52], sequence-only ESM3 [53] and ESMC [54] were scored with the mutated residue masked, using the alternate-minus-reference amino-acid log-likelihood ratio. This is called masked-marginal scoring. ESM1v scores were averaged across five checkpoints. Inputs were limited to 1,022 residues; longer proteins were cropped around the mutation for 948 variants per model. Pearson and Spearman coefficients were computed on the full cohort (Table S7), with *P* values from two-sided *t-*tests. They are descriptive because variants can share proteins or encoded substitutions.

#### *Fusarium* variant data

Whole-genome resequencing reads from *F. graminearum* isolates were aligned to the PH-1 reference (GCF_000240135.3; four chromosomes), and reads from 113 *F. verticillioides* isolates were aligned to the 7600 reference (GCF_000149555.1; 11 chromosomes), both with BWA-MEM. Sequencing adapters and low-quality bases were removed before alignment. Variants were identified with GATK HaplotypeCaller using haploid genotype calling (sample ploidy 1), followed by joint genotyping with GenotypeGVCFs, and were annotated with SnpEff [96]. We used the high-coverage (HC) set, which contains variant sites at which at least 50% of the isolates have sufficient sequencing coverage. One *F. pseudograminearum* isolate (BioSample SAMN02981337) in the original PH-1 call set was removed as an outgroup, together with the alleles that only it carried, leaving 512 *F. graminearum* isolates. The minor allele frequency (MAF) per variant site, the proportion of isolates that carry its less frequent allele, was computed across all isolates of each cohort. The final HC sets contain 2,485,599 (PH-1) and 1,227,771 (7600) variants (Table S8).

#### Fusarium scoring

All four DNA models scored the same 1,024-bp windows centered on each variant (511 bp upstream and 512 bp downstream), with the same scores as in yeast and B71: FunDLM and NTv3 used the masked log-likelihood ratio, and Evo 2 the change in the log-likelihood of the whole window (see External models section); NTv3-650M is the `NTv3_650M_pre` checkpoint. Evo 2 and NTv3 do not score insertions or deletions, and FunDLM’s single-position score is undefined for them. Therefore, the analysis was restricted to SNVs. Protein scores used the reference protein with the mutated residue visible (wild-type-marginal scoring) and the ESM1v checkpoint. Unlike the masked-marginal scores used for yeast, wild-type-marginal scores need one model pass per protein instead of one per mutated position and therefore scale to hundreds of thousands of variants (Note S2). Protein scores were defined only for missense variants. DNA and protein scores were matched by genome, chromosome, position, and allele, and each HC variant was used once. We retained missense SNVs with a single clearly defined amino acid change. The affected gene had to have a protein sequence to be scored. The reference amino acid had to match the corresponding position in that sequence. We also required finite scores from all nine models. This yielded 423,959 variants in PH-1 and 218,381 in 7600 (Note S2).

#### *Fusarium* allele frequencies and variant classes

Variant sites at which every isolate carried the alternate allele (i.e., MAF of 0) were excluded. Within each genome, we computed the Spearman correlation between each model’s score and MAF, and the odds ratio for a rare allele (MAF *<* 1%) among the 1% most deleterious scores compared with the remaining variants, with a Woolf 95% interval. A MAF below 1% corresponds to singletons among the 113 *F. verticillioides* isolates and to at most five carriers among the 512 *F. graminearum* isolates. Variant-class AUROCs used all unique HC SNVs scored by the four DNA models, with SnpEff results defining the missense, stop-gained, and synonymous classes.

#### *Fusarium* statistics

We computed Pearson and Spearman correlations separately for each genome. Each DNA model’s summary is the equally weighted mean of its correlations with the five protein families. Pearson correlations are the primary measure of agreement between DNA and protein scores, which are both log-likelihood ratios, and the confidence intervals refer to them. The corresponding Spearman correlations are reported alongside (Table S7). The association between scores and MAF uses the rank-based Spearman correlation because allele frequencies are strongly skewed toward rare alleles. *P* values of correlation coefficients are from two-sided *t*-tests and do not account for the dependence among variants of the same gene, which the resampling intervals do. Confidence intervals for Pearson summaries and model differences were estimated using 2,000 resamples of whole genes across the genome (seed 42), including all variants and all nine scores together. We repeated this procedure with 100-kb genomic blocks to assess spatial dependencies. Intervals are pointwise and conditional on the evaluated genomes and checkpoints (Note S2).

### 5.6 Mini-chromosome and centromere fine-tuning

#### Adapters and optimization

Fine-tuning started from the pre-trained weights and used low-rank adaptation (LoRA [61]) with rank 8, scaling *α* = 32 and dropout 0.1 on the input and output projections (`in_proj` and `out_proj`) of every Mamba-2 block, together with a randomly initialized classification head; all pre-trained weights, including the convolution, state-space, and normalization parameters, were frozen. Although the forward and reverse directions share these projections in the pre-trained model, the adapter adds separate low-rank matrices to each direction, giving 2.42 million trainable adapter parameters for Small-1024bp and 11.32 million for Medium-1024bp (1.2% of 938 million counted per direction), plus a 1,536-parameter classification head. The hidden states of each strand are averaged over positions, the head is applied to each strand, and the two strands’ logits are averaged, so a window and its reverse complement receive the same prediction. Models were trained with AdamW, cosine learning-rate decay, weight decay 0.01, and seed 42 on the training partition, with 5% of training windows held out for validation. The validation windows were used only to monitor training, and the reported adapters are the final checkpoints for each schedule; the learning rates and schedules were set per task and were not tuned systematically. Centromere classifiers used a peak learning rate of 10*^−^*^5^ and gradient clipping at 0.5 for about three epochs (Small-1024bp: 192 windows per step, 25,008 steps, 2,501 warm-up steps, bfloat16; Medium-1024bp: 84 windows per step, 60,015 steps, 5,000 warm-up steps, float16). Mini-chromosome classifiers used a peak learning rate of 10*^−^*^4^ with 2,700 warm-up steps and gradient clipping at 1.0 (Small-1024bp and Medium-1024bp: 512 windows per step, 27,000 steps, 1 epoch, bfloat16). Class probabilities were obtained from the softmax of the two output logits; threshold metrics use a probability of 0.5.

#### Mini-chromosome data

Training windows were derived from the six *Pyricularia* assemblies used to train MiniC [33]: 70-15 [97], B71Ref2 [58, 59], MZ5-1-6 [98], LpKY97 [99], O-135 [67] and TF05 [100], four of which carry confirmed mini-chromosomes. Core and mini-chromosome sequences were tiled into 1,024-bp windows with step sizes of 27 bp (core) and 1 bp (mini) to balance the classes. Because sequences shared between the compartments cannot discriminate them, every window was aligned with BWA [101] to a reference of sequences common to the core and mini compartments of the training strains (defined by whole-genome alignments and merged with the mitochondrial genome), and windows with a confident alignment (*≥*256 identical bases, *≤*10% mismatches, *≤*50% soft-clipped) were discarded.

Windows containing non-ACGT characters or exact duplicates were removed, giving 13,655,061 training and 718,688 validation windows. The test set applied the same procedure to non-overlapping windows of four additional assemblies from the *Eleusine* (Br62), *Lolium* (G239), *Oryza* (O-137) and *Setaria* (JP37) lineages. Identical DNA sequences were counted only once when evaluating the four test isolates together, giving 162,080 unique windows (4,551 mini-chromosomal). For per-isolate results and genome tracks, we kept each retained window at its original genomic position, including repeated sequences (Fig. 5B-D; Table S13).

#### MiniC baseline

We applied the published MiniC model, a bidirectional LSTM, over 99-bp reads represented as eleven 9-mers [33] to the same test windows. Each 1,024-bp window was cut into ten non-overlapping 99-bp reads, and their predicted probabilities were averaged. The final 34 bases were not used by MiniC.

#### Centromere data

Centromeres of Guy11 (GCA_002368485.1 [102]) were taken from the published CENP-A ChIP-seq annotation [30]. For Br62 (*P. oryzae*, *Eleusine* lineage) and Br36 (*P. pennisetigena*), the GFP-tagged CENP-A construct of Yadav et al. [30] (Addgene #116898) was introduced by transformation, and CENP-A-bound chromatin was profiled by CUT&Tag (anti-GFP antibody ab290, Abcam; CUT&Tag-IT kit 53165, Active Motif) with sequencing at Novogene. Reads were trimmed with Trimmomatic 0.38 [103], aligned to the Br62v1 or Br36v1 assemblies with BWA 0.7.17 [101], and broad peaks were called with MACS2 2.2.9.1 [104] (`--broad -g 4.5e+7 --broad-cutoff 0.1`); peaks within 60 kb were merged to define centromeres. (Table S16). Non-centromeric sequence was defined as the complement of the centromeres extended by 50 kb on each side and split into low-GC (*<*35%) and high-GC (*≥*35%) fractions by the GC content of 5-kb segments. Centromeric, low-GC and high-GC sequences were tiled into 1,024-bp windows with steps of 3, 20, and 256 bp, respectively, to produce a balanced training set of 1,600,397 windows (plus 84,232 validation windows) from Guy11, Br36, and Br62 chromosomes 1-5 and 7. Chromosome 6 of Br62 was withheld entirely; its 33,166 centromeric and 35,002 non-centromeric windows form the test set.

#### Baselines and similarity to the training sequence

The 6-mer baseline counts all 6-mers in each 1,024-bp window, merging each 6-mer with its reverse complement (2,080 features), and fits a logistic regression on the frequencies, choosing the regularization strength on the validation windows (highest AP); for the mini-chromosome and centromere tasks, it was trained on a random 400,000 of the training windows (seed 42). The frozen-embedding probe averages the final hidden states of the unadapted FunDLM-Medium-1024bp model across positions and strands, then fits a logistic regression to them in the same way, using the same 400,000 centromere training windows. The homology baseline aligns every test window with BLAST (E-value *≤* 10*^−^*^10^) to the sequences from which the positive and the negative training windows were extracted, and scores it as the best bit score against the positive sequence minus that against the negative sequence (zero when there is no hit). We also grouped windows by their best BLAST alignment to the training sequences. Windows aligning over less than half their length formed a separate group. The remaining windows were grouped by identity within the aligned region: below 98%, 98% to less than 99.9%, or 99.9% or higher.

#### GC analyses

The GC fraction of every test window was computed from its sequence. The low-GC reference ranks windows by GC fraction alone, from lowest to highest, so that a lower GC fraction counts as more centromere-like, and has no fitted parameters. GC-stratified metrics used windows below and at or above 35% GC. For GC-bin standardization, windows were assigned to fixed GC bins (2.5, 5, or 10 percentage points); bins lacking either class were excluded; and both classes were reweighted to a common bin distribution (inverse-count weights) before computing the weighted AUROC and AP.

#### Genome-wide B71 scan

The B71Ref2 assembly (GCA_004785725.2) was tiled into non-overlapping 1,024-bp windows over the seven core chromosomes and the mini-chromosome (43,753 windows containing only A, C, G and T), each window was scored with both fine-tuned centromere classifiers, and windows whose midpoints fall within the centromere intervals of B71 [30], transferred to B71Ref2 coordinates, were labeled centromeric (650 windows). For each chromosome, contiguous segments in which the 20-window running median exceeded 0.5 were compared with the annotated interval. **Statistics.** Window-level confidence intervals used 2,000 resamples within each class. These describe sampling uncertainty conditional on the evaluated windows; neighboring windows are correlated, so the held-out isolates and chromosomes define the scope of generalization. Performance was summarized across test sets and within individual isolates (Tables S13 and S14).

### 5.7 Histone-mark fine-tuning and genome-wide scan

#### Data

ChIP-seq peaks for the histone marks H3K27me3, H3K4me3 and H3K9me3 were collected for the blast-fungus isolates Br48, Guy11, O-135, O-137 and O-219; O-219 lacks H3K4me3 peaks. Br48 H3K27me3 and H3K9me3 peaks were called with MACS2 [104] on public ChIP-seq data; the remaining peak sets were provided by the David Cook laboratory. Peak and control intervals were restricted to regions of at least fivefold mappability, using whole-genome sequencing Illumina reads with at least 40x genome coverage. For each mark, peak intervals extended by 100 bp on either side were tiled into 1,024-bp windows with mark-specific steps (177, 182, and 46 bp for H3K27me3, H3K4me3, and H3K9me3, respectively), and control intervals (the mappable complement of the peaks) were tiled non-overlapping. Windows containing non-ACGT bases were removed, and each sequence was retained only once. When identical copies of a sequence carried opposite labels for the same mark (one copy in a peak, the other in a control region), all copies were discarded. Test windows that shared a sequence with a training isolate were also discarded. Windows were split 95%/5% into training and validation sets, and O-137 was held out entirely: this gave 234,210 training and 59,511 test windows for H3K27me3 (isolates Br48, Guy11, O-135, O-219), 154,594 and 54,258 for H3K4me3 (Br48, Guy11, O-135), and 245,893 and 66,686 for H3K9me3 (Br48, Guy11, O-135, O-219). The multi-label dataset used the union of the three marks’ windows across the same four training isolates, labeling each window per mark by 50% peak or control overlap, and discarding windows with an undefined label for any mark measured in its isolate; the H3K4me3 label for O-219 windows was marked as unmeasured. It contains 521,168 training and 154,002 O-137 test windows (Note S3).

#### Adapters and evaluation

All histone-mark classifiers fine-tune FunDLM-Medium-1024bp with the same LoRA settings as the mini-chromosome and centromere prediction tasks. We trained one binary adapter per mark and one multi-label adapter for all three marks. Each single-mark adapter had two outputs (peak and non-peak) with a softmax. The multi-label adapter had three independent sigmoid outputs trained with binary cross-entropy averaged over the measured labels, because a window can carry more than one mark; it is therefore a multi-task model with one binary output per mark that shares a single adapter, and the unmeasured O-219 H3K4me3 labels did not contribute to its loss. All adapters were trained with AdamW for three epochs at 128 windows per step, using a peak learning rate of 10*^−^*^4^ with cosine decay, a warm-up of 100 steps (single-mark) or 300 steps (multi-label), weight decay of 0.01, gradient clipping at 1.0, seed 42, and bfloat16 precision. Threshold metrics use a probability of 0.5. Each adapter was evaluated on its complete O-137 test set, and the two strategies were compared on matched cohorts of windows shared by both test sets with identical sequence and labels (59,240 for H3K27me3, 53,970 for H3K4me3, 66,462 for H3K9me3). Matched-cohort intervals and multi-label-minus-single-mark differences use 2,000 paired resamples of 100-kb genomic blocks, assigned by window midpoint (seed 20260929). For the genome-wide scan, the O-137 assembly was tiled into 43,159 non-overlapping 1,024-bp windows containing only A, C, G, and T over the seven core chromosomes and the mini-chromosome; every window was scored with all four adapters, labeled positive for a mark when its midpoint fell inside that mark’s mappable peaks, and summarized with 2,000 within-class window resamples, as for the B71 scan. Sequence with less than fivefold whole-genome read coverage, where no peak could be called, therefore counts as unmarked; we call windows with fewer than half of their bases at this coverage low-coverage windows. High-scoring regions are segments in which the 20-window running median exceeds 0.5.

#### Held-out-chromosome evaluation

To test prediction on sequence without close homologs in training, we also trained single-mark adapters with whole chromosomes withheld from all five isolates. Because chromosome names differ among the assemblies and some chromosomes carry rearranged segments of others, every 10-kb tile of each genome was aligned with BLAST to Guy11 and assigned to the Guy11 core chromosome it matched best; tiles without a clear match took the assignment of the nearest assigned tile, and a 110-kb running majority removed isolated repeat matches. Fold *k* (*k* = 1*, . . . ,* 7) tested all windows assigned to Guy11 chromosome *k* in the five isolates and trained on the rest; mini-chromosomes, which have no counterpart among the core chromosomes, remained in training in every fold. Windows, filtering, the 95%/5% training-validation split, and training settings were as above, giving 21 adapters (seven folds for each of three marks). As a model-free reference, every O-137 test window was aligned with BLAST to the other four isolates, and windows with alignments covering at least 900 of their 1,024 bp were scored by the mean label of these homologs (0.5 when no labeled homolog was found). The two designs were compared on the same O-137 core-chromosome test windows, with intervals and paired differences from 2,000 resamples of 100-kb genomic blocks; in the genome-wide O-137 scan, each core-chromosome window was scored by the adapter whose fold withheld its chromosome (Note S3).

### 5.8 Software

Pre-training and fine-tuning were implemented with PyTorch and Hugging Face Transformers 4.49 [94], PEFT and `mamba-ssm 2.2`; analyses used `scikit-learn, pandas`, and `matplotlib`. All analysis and figure code is in the project repository (Availability of data and materials).

## Supplementary information

Additional file 1: Supplementary Notes S1–S3 and Supplementary Figures S1–S9 (PDF). Additional file 2: Supplementary Tables S1–S18 (XLSX).

## Declarations

### Ethics approval and consent to participate

Not applicable.

### Consent for publication

Not applicable.

### Availability of data and materials

The four FunDLM models are available on the Hugging Face collections (https://huggingface.co/collections/PlantG3/fundlm-models), together with the repeat-filtered pre-training datasets (https://huggingface.co/collections/PlantG3/fundlm-dataset) and the fine-tuned adapters (https://huggingface.co/collections/PlantG3/fine-tuned-fundlm). Code for data preparation, pre-training, zero-shot scoring, fine-tuning, and all analyses, the variant benchmark files, the model scores, and the fine-tuning predictions are available at https://github.com/gnikesh/FunDLM. Pre-training used public NCBI reference assemblies (Table S2). CENP-A CUT&Tag data for Br36 and Br62 are being deposited in the NCBI Sequence Read Archive, and the accession number will be provided before publication. *Fusarium* variant calls (VCF and HDF5) for PH-1 and 7600, the variant score table of the 512-isolate cohort with allele frequencies, and the scripts for *Fusarium* tables are available from the MaizeGDB Public Collection Globus endpoint.

### Authors’ contributions

NG and SL conceptualized the study and experiments; NG developed the models and conducted the pre-training, zero-shot, and fine-tuning experiments; AM fine-tuned the centromere models; RB, LC, and HL contributed one or more genome assemblies and CUT&Tag data used in this study; D.Cook provided the histone ChIP-seq peak data; CA and HSK generated the *Fusarium* variant datasets and the cross-model variant scores and performed the *Fusarium* population analyses; JHT and FFW provided computational resources on HiPerGator at the University of Florida; D.Caragea and SL supervised the project; NG, D.Caragea, and SL drafted the manuscript; and all authors reviewed and revised the manuscript.

## Acknowledgements

Model pre-training was supported by the Amazon Web Services (AWS) Cloud to Table initiative through an award in AWS Promotional Credits; we thank Niris Okram and Travis Berkley (Sr. Solutions Architects), Sam Ventsam (Higher Education Enterprise Account Manager for Kansas, Nebraska, Iowa, and Minnesota), and Laura Boykin Okalebo (US Higher Education Research Computing Solutions) of AWS for their support. Fine-tuning and pre-training for some models were performed on the HiPerGator supercomputer at the University of Florida Research Computing. This work used Bridges-2 [105] at Pittsburgh Supercomputing Center through allocation CIS251368 from the Advanced Cyberinfrastructure Coordination Ecosystem: Services & Support (ACCESS) program [106], which is supported by U.S. National Science Foundation grants #2138259, #2138286, #2138307, #2137603, and #2138296.

