## Additional file 1: Supplementary Notes and Figures for "FunDLM: A Foundation DNA Language Model for Fungi"

### Supplementary Notes, Tables and Figures for FunDLM: A Foundation DNA Language Model for Fungi


Gyawali et al.


#### Contents



- Note S1: selection of the repeat-filtering strategy with proxy models
- Note S2: Fusarium cohort and score-comparison methods
- Note S3: histone-mark datasets, single-mark versus multi-label comparison, and held-out-chromosome design
- Figure S1: yeast benchmark composition and uncertainty
- Figure S2: score correlation in Fusarium
- Figure S3: allele-frequency and variant-class analyses in Fusarium
- Figure S4: mini-chromosome predictions in Br62, O-137, and JP37
- Figure S5: centromere sequence alignments
- Figure S6: centromere prediction and GC content
- Figure S7: B71 centromere predictions from Small-1024bp
- Figure S8: genome-wide histone-mark prediction in O-137
- Figure S9: histone-mark prediction with chromosomes held out



Additional file 2 is the accompanying workbook with Supplementary Tables S1–S18, one table per worksheet, with table number and description in the first row. Table S1 compares DNA sequence models trained on fungal genomes, Table S2 lists the pre-training genomes, Tables S3-S11 report zero-shot variant scoring (Tables S8-S10 the Fusarium cohorts and their allele-frequency and variant-class analyses), and Tables S12–S18 the fine-tuned tasks.

#### Supplementary Note S1. Selection of the repeat-filtering strategy with proxy models

Fungal genomes vary by almost two orders of magnitude in repeat content, and repeats disproportionately contribute to the pre-training loss of DNA language models when left untreated. Before pre-training the FunDLM models, we compared four ways of preparing the 512-bp training windows: (i) no filtering (NoLCR); (ii) removal of windows that are entirely soft-masked, that is, that lie completely inside annotated repeats (LCR); and (iii, iv) LCR combined with removal of windows whose median within-genome 15-mer count (the per-window repeat index) exceeds 5 (LCR-M5) or 10 (LCR-M10). Each strategy was applied to the same random sample of 512-bp windows before filtering, so that the filters differ in the number of windows they remove (175,780 training windows without filtering, 144,851 after LCR, 136,122 after LCR-M5 and 138,683 after LCR-M10).

For each filtered dataset, one proxy model with the FunDLM architecture at reduced size (10 layers, width 384, state dimension 16; 10.4 million parameters) was pre-trained with identical optimization settings (AdamW, learning rate $2 \times 10^{-4}$, cosine schedule, 120,000 steps with an effective batch size of 512). The proxy models were then scored zero-shot on the yeast missense-versus-synonymous benchmark used in the main text (the same 5,526 missense variants and 9,982 synonymous controls).

Removing fully masked windows improved separation relative to no filtering (AUROC 0.550 versus 0.546), and the two moderate repeat-index cutoffs improved it further and almost equally (AUROC 0.554 for LCR-M5 and 0.553 for LCR-M10). LCR-M5 had the highest average precision (0.444 versus 0.438 for LCR-M10, 0.434 for LCR, and 0.431 for NoLCR). We therefore prepared the final 512- and 1,024-bp pre-training datasets with the LCR-M5 rule. Because each condition was trained once and the intervals of the four conditions overlap, this selection is an empirical choice among the evaluated checkpoints rather than evidence that one setting is universally optimal; note also that the same yeast benchmark is used as the primary zero-shot endpoint in the main text, so it is not an untouched evaluation of the released models.

### Supplementary Note S2. Fusarium cohort and score-comparison methods

**One cohort for every model.** We analyzed natural variants of *Fusarium graminearum* called against the PH-1 reference genome (512 isolates) and of *F. verticillioides* called against the 7600 reference genome (113 isolates) (Table S8). We used the high-coverage (HC) set of variant calls, which contains every variant site at which at least 50% of the isolates have sufficient sequencing coverage, and counted every allele once. From it, we kept single-nucleotide substitutions (to A, C, G or T) that lie in an annotated gene and cause one unambiguous amino-acid change. Requiring finite scores from all nine models yielded 642,340 missense variants: 423,959 in PH-1 and 218,381 in 7600. Every correlation between the scores of a DNA model and those of a protein model within a genome uses that same cohort (Fig. S2; Table S7). The allele-frequency and variant-class analyses (Fig. S3; Tables S9 and S10) use the same isolates and are described in the main Methods.

**Models and scoring.** The DNA model checkpoints were obtained from the Hugging Face repository and included the following models: `gnikesh/FunDLM-Medium-1024bp` (the FunDLM repository listed in the PlantG3 collection given under Availability of data and materials), `arcinstitute/evo2_7b`, `InstaDeepAI/NTv3_100M_pre`, `InstaDeepAI/NTv3_650M_pre`. NTv3 scores mask the variant base in a 1,024-bp window and are the alternate-minus-reference log-likelihood ratio. Evo 2 scores are the log-likelihood of the alternate window minus that of the reference window, each summed over the 1,023 predicted positions of the same 1,024-bp window (511 bp upstream and 512 bp downstream of the variant), as for yeast and B71.

The protein checkpoints were `esm1b_t33_650M_UR50S`, `esm1v_t33_650M_UR90S_1`, `esm2_t33_650M_UR50D`, sequence-only `esm3-sm-open-v1` and `esmc_600m`. Protein scores are reported as wild-type marginals, with the reference residue visible, unlike yeast's masked marginals and five-checkpoint ESM1v mean.

**Paired uncertainty.** For each DNA model, we averaged its five protein-family correlation coefficients with equal weight. We resampled genes within each genome 2,000 times (seed 42), keeping all variants and all nine model scores together. This preserves dependence among variants and models; the five protein families are not independent experimental replicates. Pointwise 95% intervals are the $2.5^{th}$ and $97.5^{th}$ percentiles, conditional on the sampled genomes and fixed checkpoints (Table S7).

**Supporting checks.** Resampling 100-kb genomic blocks instead of genes gave almost the same intervals. FunDLM’s advantage over NTv3-650M was 0.101 in PH-1 (95% interval 0.097-0.106 with genes and 0.096-0.106 with blocks) and 0.109 in 7600 (0.103-0.114 with either unit).

### Supplementary Note S3. Histone-mark datasets, the single-mark versus multi-label comparison, and the held-out-chromosome design

**Datasets.** ChIP-seq peaks for H3K27me3, H3K4me3 and H3K9me3 were collected for the blast-fungus isolates Br48, Guy11, O-135, O-137 and O-219. O-219 has no H3K4me3 peaks; it contributes to the H3K27me3 and H3K9me3 single-mark training sets and to the multi-label training set, in which its H3K4me3 label is marked as unmeasured and left out of the loss. Br48 H3K27me3 and H3K9me3 peaks were called with MACS2 on public ChIP-seq data (DDBJ BioProject PRJDB15953); the remaining peak sets were provided by the David Cook laboratory. All peak and control intervals are restricted to regions of at least fivefold mappability, using whole-genome sequencing Illumina reads with at least 40x genome coverage.

For each mark, peak intervals extended by 100 bp on either side were tiled into 1,024-bp windows with mark-specific steps (177, 182 and 46 bp for H3K27me3, H3K4me3 and H3K9me3), and control intervals were tiled non-overlapping. Windows containing non-ACGT bases were dropped, every sequence was kept once, sequences labeled both positive and negative for the same mark were removed (11, 0 and 15 sequences for H3K27me3, H3K4me3 and H3K9me3), and test windows whose sequence also occurs in a training isolate were discarded (294, 335 and 464 windows). Windows were split 95/5 into training and validation sets, and isolate O-137 was held out entirely. The final single-mark datasets contain (train/valid/test) 234,210/12,327/59,511 windows for H3K27me3, 154,594/8,137/54,258 for H3K4me3 and 245,893/12,942/66,686 for H3K9me3; peak windows make up 46.6%, 44.5% and 47.1% of the three test sets. The multi-label dataset uses the union of the three marks’ windows in Br48, Guy11, O-135 and O-219, labeling each window per mark as positive when at least half of it lies in that mark’s peaks and negative when at least half lies in the controls; windows with an undefined label for any mark measured in their isolate, such as windows across a peak edge, were discarded, as were 1,282 conflicting sequences and 899 test windows shared with training isolates. It contains 521,168/27,430/154,002 windows; peak windows make up 29.8%, 21.3% and 23.6% of the test set for H3K27me3, H3K4me3 and H3K9me3.

**Full and matched cohorts.** Each adapter (i.e., fine-tuned model) was first evaluated on its own complete O-137 test set. Because the two strategies differ in windows and label rules, these full-cohort numbers are not directly comparable (Table S13). The comparison uses matched cohorts: windows present in both test sets with identical isolate, chromosome, coordinates, sequence and label, giving 59,240 windows for H3K27me3, 53,970 for H3K4me3 and 66,462 for H3K9me3. Threshold metrics use a probability of at least 0.5. Intervals and paired differences come from 2,000 resamples of 100-kb genomic blocks (blocks assigned by window midpoint, seed 20260929), drawn jointly so that both adapters are evaluated on the same windows; the intervals are conditional on the O-137 test set and the trained checkpoints. Because peak and non-peak windows are unequal in number, we report AUROC, average precision, precision, recall and F1 rather than accuracy.

The paired differences (multi-label minus single-mark) were small in every metric:

| Metric | H3K27me3 | H3K4me3 | H3K9me3 |
| --- | --- | --- | --- |
| AUROC | +0.000 (−0.001 to 0.001) | −0.001 (−0.001 to −0.000) | −0.005 (−0.011 to 0.000) |
| AP | +0.001 (−0.000 to 0.003) | −0.001 (−0.001 to 0.000) | −0.001 (−0.005 to 0.003) |
| Precision | +0.010 (0.008 to 0.013) | +0.000 (−0.001 to 0.002) | +0.002 (0.002 to 0.004) |
| Recall | −0.020 (−0.026 to −0.015) | −0.003 (−0.005 to −0.001) | −0.029 (−0.038 to −0.021) |
| F1 | −0.005 (−0.009 to −0.002) | −0.001 (−0.003 to −0.000) | −0.017 (−0.024 to −0.012) |

Parentheses give 95% interval endpoints. The two adapters ranked the windows of every mark equally well (AP differences of at most 0.001), and at the 0.5 threshold the multi-label adapter had a slightly lower recall and F1, most clearly for H3K9me3. Because the training sets differ in windows and label rules, these differences describe the two released adapters rather than an isolated effect of multi-task training.

**Genome-wide scan.** The O-137 assembly was tiled into 43,159 non-overlapping 1,024-bp ACGT windows over seven core chromosomes and the mini-chromosome, each labeled per mark by its midpoint (14.5%, 15.3% and 6.4% of windows positive for H3K27me3, H3K4me3 and H3K9me3) and scored with all four adapters (Table S13; Fig. S8). Ranking intervals resample windows within each class (2,000 draws) and, as for the B71 scan, describe sampling of the evaluated windows rather than variability across training runs. High-scoring regions are segments in which the 20-window running median exceeds 0.5. For the single-mark adapters, 161 of 192 H3K27me3 regions, 154 of 182 H3K4me3 regions and 117 of 119 H3K9me3 regions overlapped annotated peaks, covering 89.7%, 9.6% and 56.7% of each mark's peak windows: the broad H3K27me3 domains sustain running-median regions, the H3K9me3 regions cover about half of its peak windows, and the narrow, promoter-associated H3K4me3 peaks are tracked by individual window probabilities. On the mini-chromosome, 1,068 of the 1,970 windows have less than fivefold whole-genome read coverage, where peaks could not be called; this may explain part of the weaker agreement on the mini-chromosome for H3K27me3 and H3K9me3 (single-mark AUROC 0.635 and 0.719, against 0.929–0.982 and 0.930-0.969 on the core chromosomes). H3K4me3 was less affected (0.937, against 0.978-0.986), probably because most H3K4me3 peak regions are not repetitive.

**Held-out-chromosome design.** The five isolates share almost the same core chromosomes, so most O-137 test windows have a homologous counterpart in the training isolates: 95.9%, 98.0% and 92.1% of the core-chromosome test windows for H3K27me3, H3K4me3 and H3K9me3 had a labeled homolog (at least 900 of 1,024 bp aligned) in another isolate. To test the adapters on sequences without such counterparts, fold $k$ ($k = 1, \ldots, 7$) withheld chromosome $k$ of all five isolates and trained on everything else, including O-137. Chromosomes that share a name are largely homologous among the isolates, but not over their entire length, so each chromosome segment was assigned to a fold by alignment to the Guy11 chromosomes rather than by name alone (see Methods). All 35 core chromosomes of the five isolates are included; 12 of them carry a rearranged segment assigned to another fold (10.4 of 211.2 Mb in total), and these segments were withheld together with the chromosome they match, so a chromosome's sequence cannot enter training through a rearranged copy. The largest case is O-137 chromosome 7, of which 3.6 of 7.2 Mb, 3.25 Mb of it chromosome-6 sequence, belong to other folds; every other chromosome matches its namesake over at least 76% of its length (the lowest, Br48 chromosome 3, over 76.8%). Windows and filters were those of the isolate design, giving per-fold training sets of 239,968–263,431 (H3K27me3), 162,544–188,007 (H3K4me3) and 248,083–280,745 (H3K9me3) windows; O-219 contributes no H3K4me3 windows. One adapter was trained per fold and mark with the settings of the main adapters and evaluated after three epochs. On O-137, the H3K27me3 AUROC was 0.064–0.090 lower than in the isolate design on every core chromosome and the H3K4me3 AUROC 0.027–0.037 lower, with every paired interval excluding zero; for H3K9me3, the differences were smaller (0.000–0.028), and their intervals included zero on three of the seven chromosomes. Mini-chromosomes have no counterpart among the core chromosomes and remained in training in every fold, so they are evaluated only in the isolate design, where the O-137 mini-chromosome was the hardest O-137 sequence for H3K27me3 and H3K9me3 (AUROC 0.912 and 0.747). The two designs train on different window sets (the chromosome design adds O-137 and withholds one chromosome), so their comparison measures the effect of the whole design rather than of one factor (Table S18; Fig. S9).

### Supplementary Figures

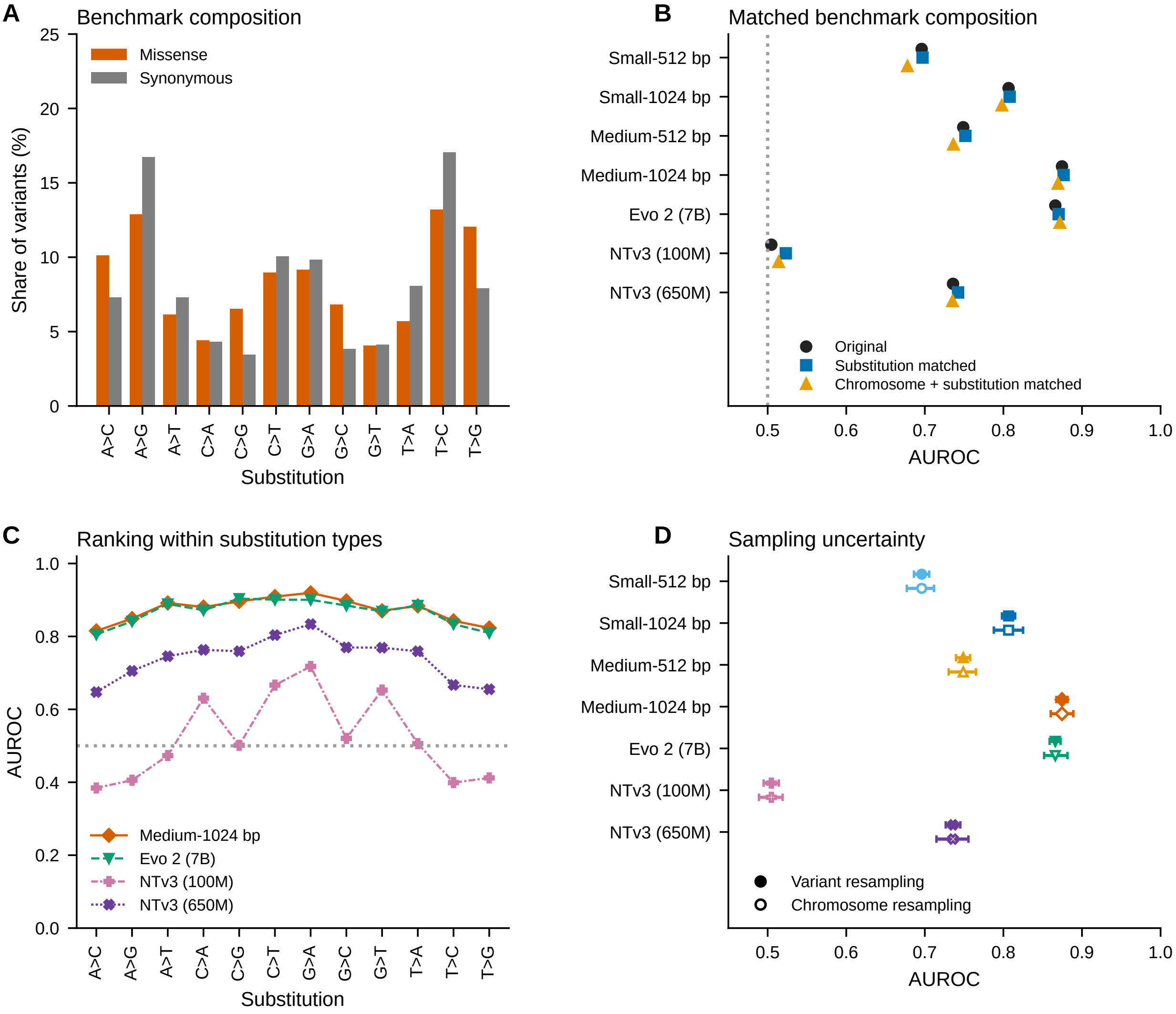


**Supplementary Figure S1: Yeast benchmark composition and uncertainty.** All analyses start with the 5,526 missense variants and 9,982 synonymous controls used in main-text Fig. 2. (**A**) Frequencies of the 12 directional nucleotide substitutions in each group. (**B**) AUROC before and after weighting the groups to have the same proportions of substitution types or chromosome-and-substitution categories. Categories lacking either class are excluded. The four FunDLM models keep their order of AUROC point estimates; after matching both substitution type and chromosome, Evo 2 ranks slightly above FunDLM-Medium-1024bp. (**C**) AUROC within each substitution type for Medium-1024bp and the generalist models. (**D**) Pooled AUROC with 95% intervals from 2,000 resamples of individual variants (filled markers) or whole chromosomes (open markers). Whole-chromosome resampling accounts for clustering among variants. Short model names omit the FunDLM- prefix. Detailed numerical outputs accompany the analysis code.

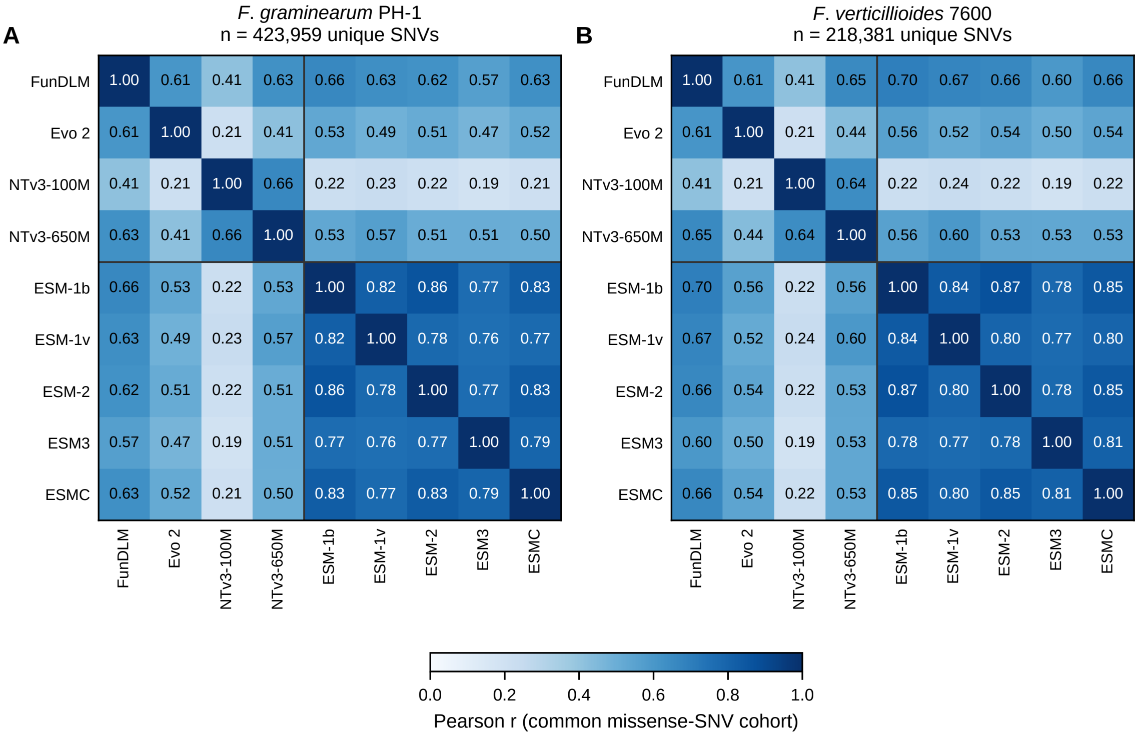


**Supplementary Figure S2: Model-score correlations in Fusarium.** Pearson correlations among the nine models for the unique missense SNVs of (**A**) *F. graminearum* PH-1 (423,959 SNVs; 512 isolates) and (**B**) *F. verticillioides* 7600 (218,381 SNVs; 113 isolates). Every cell within a panel uses the same variants, each counted once. FunDLM denotes Medium-1024bp, Evo 2 denotes 7B scored on the whole 1,024-bp window, and NTv3-650M the `NTv3_650M_pre` checkpoint. Dark lines separate DNA from protein models; both panels share the same color scale. Values describe score agreement, not phenotype accuracy (Table S7). Cohort and scoring methods are described in Note S2.

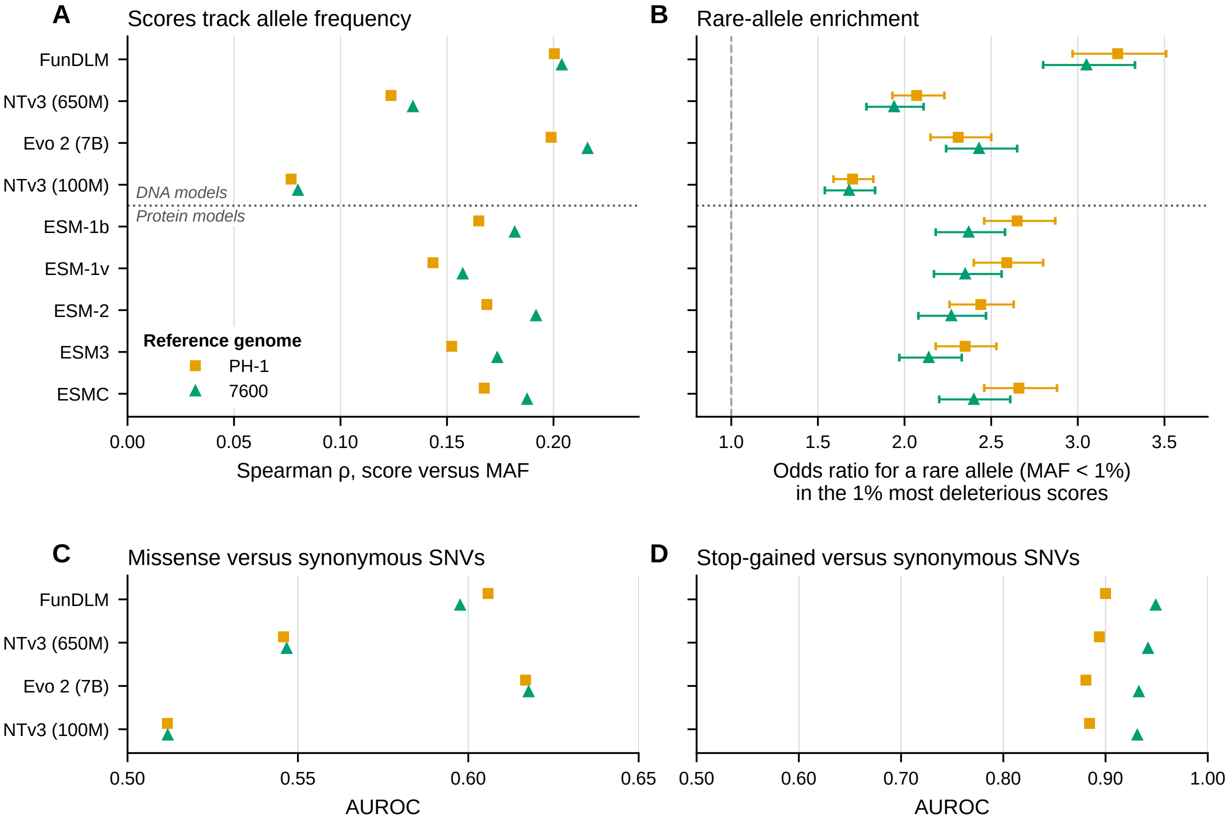


**Supplementary Figure S3: Allele-frequency and variant-class analyses in Fusarium.** (**A**) Spearman correlation between each model's score and the minor-allele frequency (MAF) in the missense cohort, by reference genome (squares, PH-1; triangles, 7600). Positive values mean that alleles ranked as more deleterious are also rarer. (**B**) Odds ratio for a rare allele (MAF $<$ 1%) among each model's 1% most deleterious scores compared with the remaining variants, with Woolf 95% intervals; the dashed line marks no enrichment. In A and B, DNA models are shown above the dotted line and protein models below it. (**C**,**D**) AUROC for separating missense (C) or stop-gained (D) SNVs from synonymous SNVs for the four DNA models; the protein models do not score synonymous variants. The x- axes of C and D start at 0.5, the AUROC of a random ranking. Markers within a row are offset vertically so that they do not overlap. FunDLM denotes FunDLM-Medium-1024bp (Tables S9 and S10). The cohort is described in Note S2.

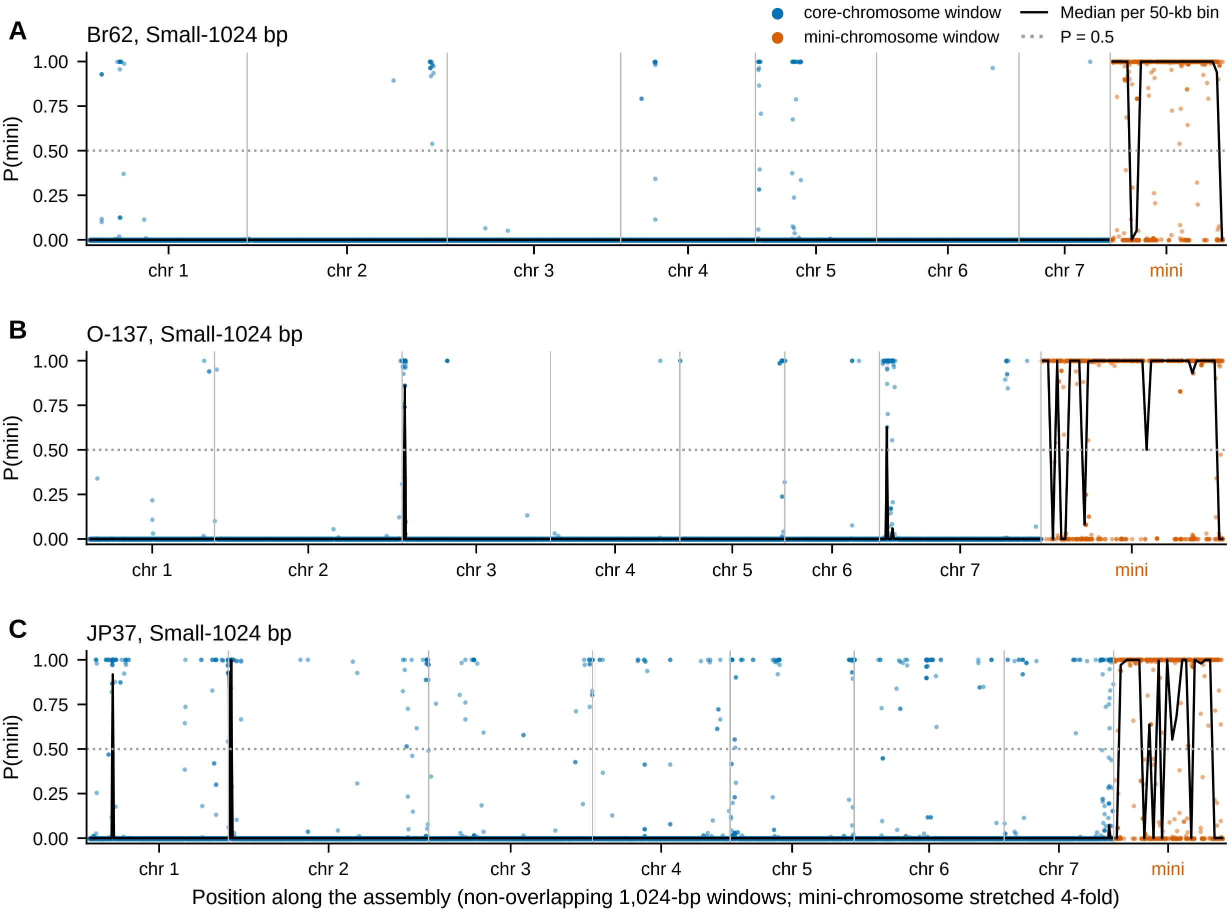


**Supplementary Figure S4: Mini-chromosome predictions in the other held-out isolates.** Small-1024bp probabilities along (**A**) Br62, (**B**) O-137, and (**C**) JP37; G239 is shown in main-text Fig. 5D. Blue points are core-chromosome windows and orange points are mini-chromosome windows. Black lines connect medians within 50-kb bins; the dotted line marks probability 0.5. Mini-chromosomes are stretched fourfold horizontally for visibility. JP37’s mini-chromosome is recognized less confidently, consistent with its lower average precision (Table S13). Some misclassified windows may result from exchanges between core and mini-chromosomes, which are known to occur in *P. oryzae*.

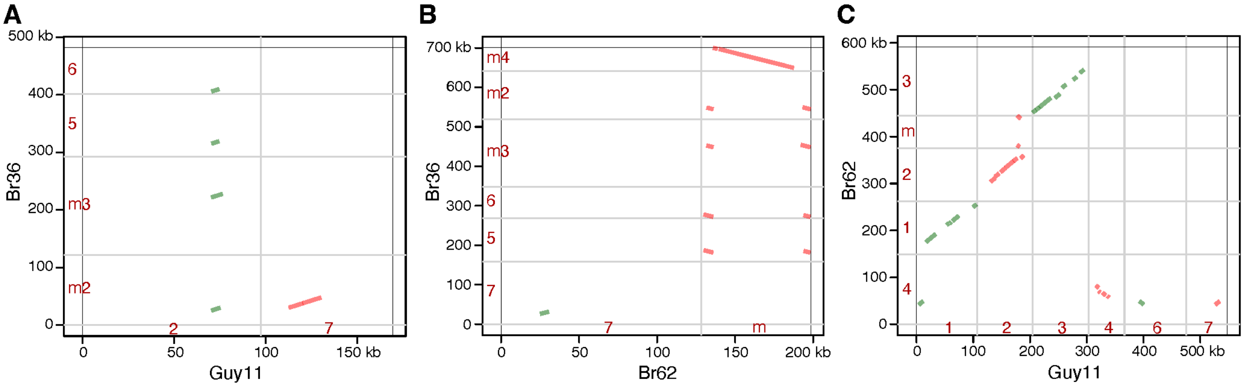


**Supplementary Figure S5: Pairwise dot-plot comparisons of centromeric sequences among three genome assemblies.** (**A**) Guy11 (x-axis) versus Br36 (y-axis); (**B**) Br62 versus Br36; (**C**) Guy11 versus Br62. Only alignments spanning at least 2.5 kb with at least 90% identity are shown. Centromeres are concatenated along each axis, separated by gray lines and identified by red chromosome labels. Labels 1–7 denote core chromosomes; m denotes the Br62 mini-chromosome, and m2–m4 denote Br36 mini-chromosomes (Br36 mini-chromosome 1 does not appear in the plots). Green and red distinguish alignments in neighboring x-axis chromosomes.

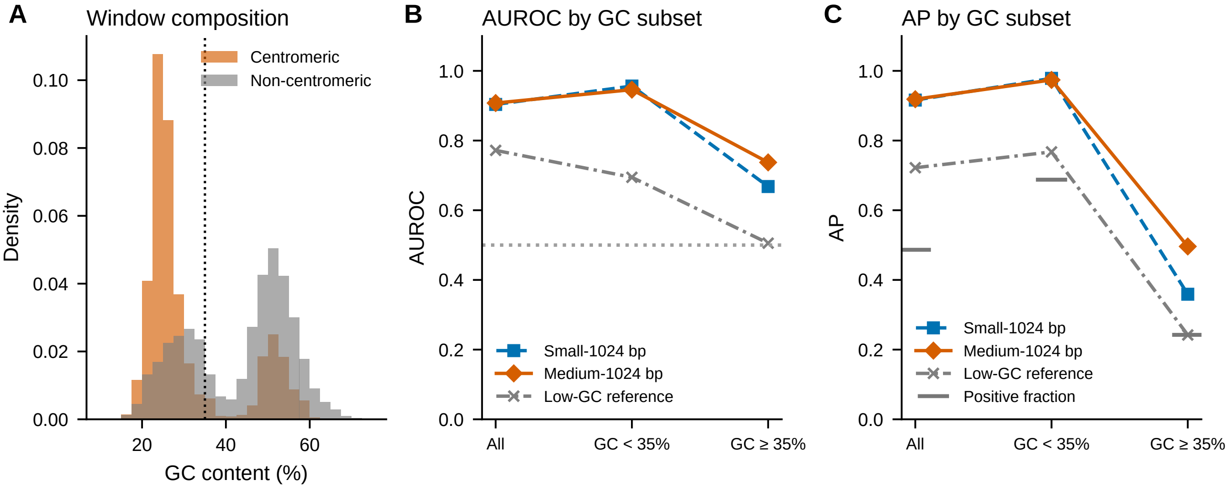


**Supplementary Figure S6: Centromere prediction and GC content.** (**A**) GC distributions for withheld Br62 chromosome-6 windows; the dotted line marks the 35% boundary used to sample training controls. (**B**) AUROC and (**C**) average precision (AP) on all windows and the low- and high-GC subsets. The low-GC reference ranks windows by GC content alone, from lowest to highest, so that a lower GC content counts as more centromere-like. Short gray horizontal marks in C indicate each subset's positive fraction, the reference for AP; compare models within a subset. GC-rich centromeric windows are harder to distinguish (Table S14). Main-text Fig. 6B shows the separate GC-matching analysis.

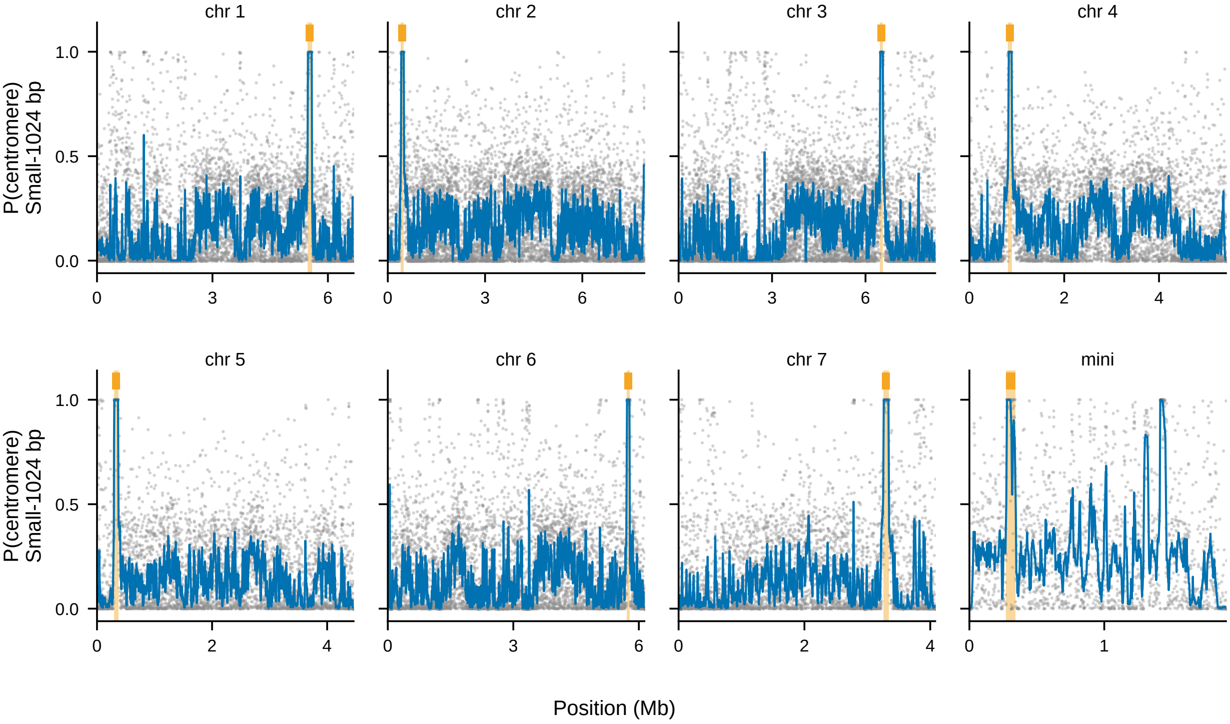


**Supplementary Figure S7: B71 centromere predictions from Small-1024bp.** Gray points show non-overlapping 1,024-bp windows; colored lines show 20-window running medians. Orange bands mark CENP-A centromeres; top bars span at least 3% of chromosome width for visibility. Every centromere lies in a region with median probability above 0.5, but the adapter also calls 6.6% of the other core-chromosome windows centromeric, which gives one to three such regions per core chromosome and 11 on the mini-chromosome (Table S15). Medium-1024bp, with one region per core chromosome, is shown in the main-text Fig. 6D.

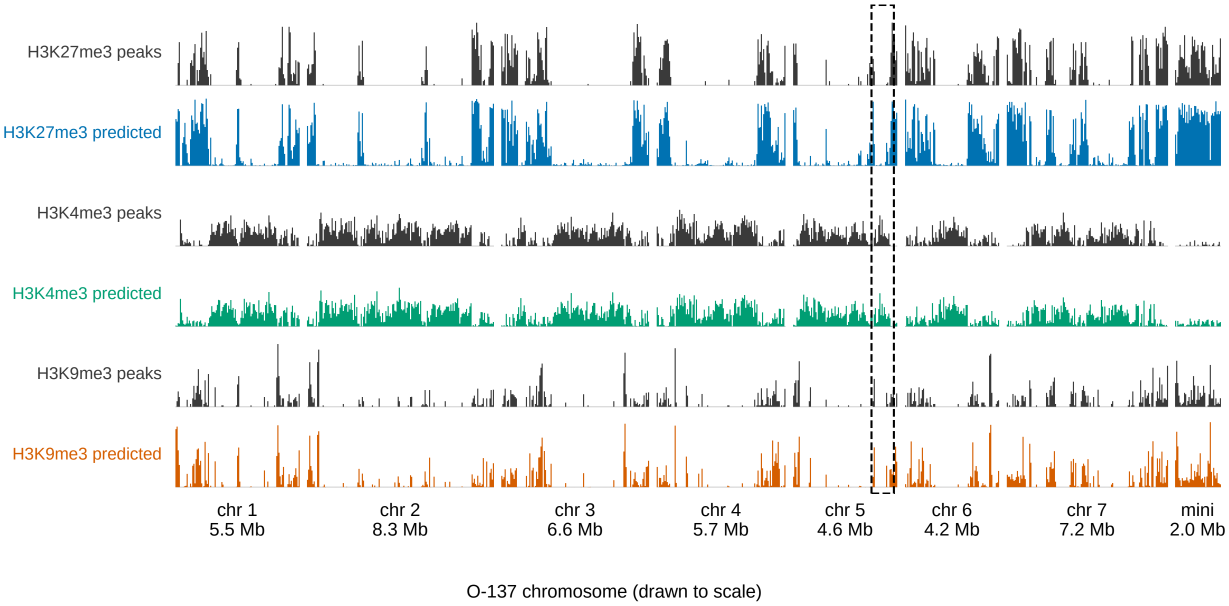


**Supplementary Figure S8: Genome-wide histone-mark predictions in the held-out O-137 isolate.** All chromosomes are drawn side by side to scale (chr1–chr7 and the mini-chromosome; lengths under the labels). For each mark, the gray track shows the fraction of 1,024-bp windows inside ChIP-seq peaks and the colored track the mean single-mark probability, both per 50-kb bin on the same 0–1 scale, so their shapes can be compared directly. The dashed box marks the region enlarged in the main-text Fig. 7D. The adapters were fine-tuned on other isolates (see Methods); O-137 was used neither in pre-training nor in fine-tuning. Predictions follow the broad H3K27me3 and H3K9me3 domains and the sparser H3K4me3 peaks on every core chromosome, and less closely on the mini-chromosome, where 54% of the windows lack the read coverage needed to call peaks (Note S3; Table S13).

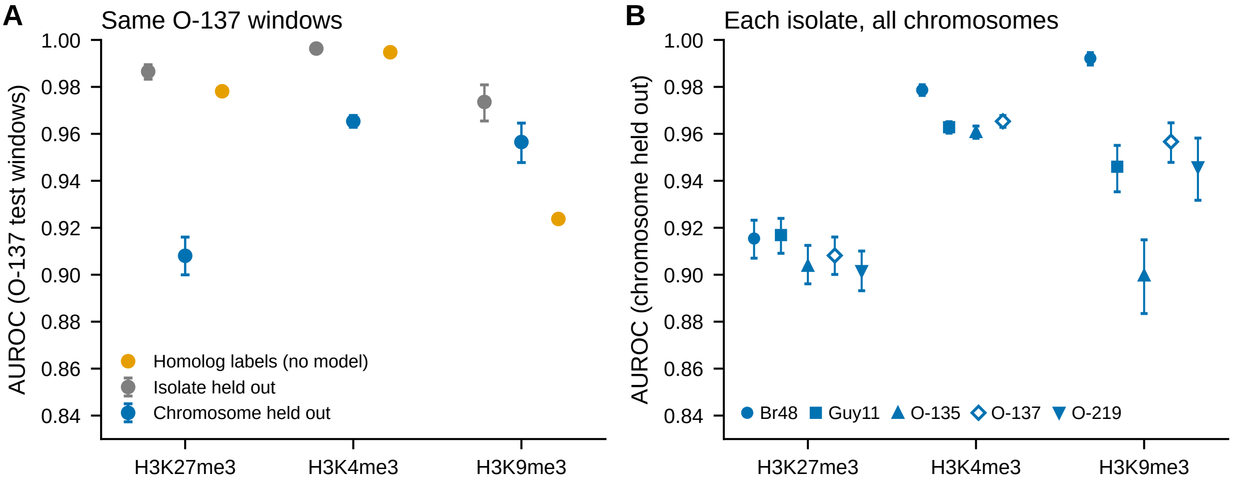


**Supplementary Figure S9: Histone-mark prediction with chromosomes held out.** (**A**) AUROC on the same O-137 core-chromosome test windows for the main-text adapters, trained on four other isolates (isolate held out, gray), for adapters trained on all five isolates with the window’s chromosome withheld from every isolate (chromosome held out, blue), and for labels copied from homologous windows in the other four isolates without a model (homolog labels, orange). (**B**) Chromosome-held-out AUROC in each isolate, pooled over the seven withheld chromosomes; marker shapes denote isolates, and O-137 is drawn open. O-219 has no H3K4me3 data. Error bars are 95% intervals from 2,000 resamples of 100-kb genomic blocks; some are smaller than the markers (Table S18; Note S3).
